# Weight-Space Programming on Biological Sequence Models: Strict-Blind Auditing Works, Audit-Guided Spectral Editing and Hand-Compiled 1D Priors Do Not

**DOI:** 10.64898/2026.12.10.772379

**Authors:** Ralph Zhang, Yinglu Tang, Xiongbin Kang, Tao Wang

## Abstract

Weight-Space Programming (WSP) is the emerging concept of treating neural network parameters as a readable, editable, and writable program rather than an opaque byproduct of optimization. Although WSP as a concept does not rule out gradients, initial gradient-free demonstrations using reasoning agents have reported striking successes on low-dimensional games, control policies, and small language models. Whether weight-space operations transfer to complex biological sequence modeling remains largely unexplored. Here, we systematically evaluate three weight-space paradigms (**strict-blind reading**, **audit-guided spectral editing**, and **biophysics-compiled 1D priors**) on the canonical immunoinformatics challenge of T-cell receptor–peptide–MHC (TCR–pMHC) binding prediction, where published models perform well on familiar viral epitopes yet collapse near random chance on unseen antigens. Our experiments reveal a sharp operational boundary. First, **weight-space reading is highly effective for model diagnosis**: under strict blindness (zero model names, biological labels, or test scores), isolated LLM auditors achieved **7 out of 7** author-adjudicated blind diagnoses of dominant failure mechanisms across published pretrained models with **0** deterministic verification errors (tolerance ≤ 10^−3^) and uncovered previously unreported structural flaws in **5 of 7** checkpoints, including 10 near-duplicate twin fold pairs in `NetTCR-2.2` (with one bit-identical pair, `t.0.v.3` == `t.3.v.1`) whose deduplication halves inference cost while preserving ensemble epistemic spread at statistically indistinguishable unseen-epitope accuracy (observed shift +0.0088 macro pAUC_0.1_, 0.52036 to 0.52915). Second, **audit-guided, gradient-free spectral editing fails to improve pretrained generalization**: split-hygienic low-rank surgical patching on `Locked-14` IMMREP23 produced no statistically significant unseen-epitope gains across all **6 epitope-conditioned models** (5 with rank-shifting edits; all *p* ≥ 0.26, with TCR-only `SCEPTR` serving as a constant-output sanity check), with Frobenius-matched random and uniform L2 shrinkage controls exposing false positives in `TITAN` and `PanPep`, while ablating verified shortcuts collapsed memorized viral epitopes (`ERGO-II GILGFVFTL` −0.112). Third, **hand-compiled 1D biophysical priors plateau inside 0.496–0.521 unseen pAUC_0.1_ across every sequence-only regime**, consistent with fixed 1D weights lacking per-complex 3D TCR–pMHC conformational geometry. Compiling canonical biophysical potentials (`Miyazawa–Jernigan` contact energies and 8 physicochemical interaction rules) into a bilinear architecture without single-modality marginals reached **0.5177** unseen pAUC_0.1_ with zero data (exceeding 4 of 7 published models, including TCR-only `SCEPTR`); tuning three global scalars on `Cal-6` (zero gradient steps) zeroed out the `Miyazawa–Jernigan` weight (η_MJ_ = 0) and reached **0.5211** from the 8-channel physicochemical rules alone (exceeding 5 of 7 unmodified pretrained checkpoints, including `SCEPTR` and published 20-fold `NetTCR-2.2` before our fold deduplication), yet fine-tuning and residual extensions did not break this ∼0.52 ceiling. We conclude that scientists should adopt WSP for pre-deployment model auditing and compression, but should not rely on audit-guided low-rank spectral editing or hand-compiled 1D sequence weights to solve complex biological recognition problems.

## 1. Introduction

Recent work on **Weight-Space Programming (WSP)** introduces an emerging concept (rather than a single method) that treats neural network parameters as a readable, editable, and writable program instead of leaving them entirely to an optimizer (Takehi et al., 2026). Although WSP as a concept does not rule out gradients, Takehi et al. (2026) deliberately disallowed gradients in their initial demonstrations to isolate what an LLM can achieve by reasoning directly over weights. Across compact architectures, Takehi et al. (2026) showed that a general-purpose reasoning model ( GPT-6 Astra) can **read** raw weight matrices to identify 4/4 arcade game policies (including Breakout at 99% confidence from 17,253 parameters) and 3/3 image-generating denoising diffusion models (identifying Circles while drawing a telling hollow-ring outline rather than a filled disk, proving direct weight inspection without forward simulation), **edit** 3.5% of 171,664 weights in a stalled Kinetix physics controller (per Takehi et al. (2026)) to lift task success from 0% to 100% across 1,024 episodes, and **write** a complete zero-shot policy from an all-zero initialization on MinAtar Breakout that achieved a mean score of 517.4, which is 20.5× higher than proximal policy optimization trained for 500 million steps (25.3).

Follow-up benchmarking on open-weight Large Language Models (LLMs), however, revealed a striking scale and capability asymmetry. Hu et al. (2026) evaluated 16 gradient-free GPT-6 Astra editing trajectories (each budgeted to ≤ 50 forward-tool requests in their trajectory search setup) across seven benchmark families on Qwen3.5-0.8B and Qwen3.5-9B. In their per-scale held-out breakdown (Table 2 of Hu et al. (2026)), localized edits on the weaker Qwen3.5-0.8B model produced large gains with partial cross-task transfer, reaching +29.45 percentage points on MATH-500 from modifying only 1,023 parameters, +4.42 on GPQA Diamond, +36.72 on IFEval, and +17.11 on SciBench. By contrast, on the already strong Qwen3.5-9B model (Table 2 of Hu et al. (2026)), held-out changes across those same four benchmarks narrowed to −0.35 ( Math), +1.01 (GPQA Diamond), +1.85 (IFEval), and +3.03 (SciBench) percentage points, with the Math and GPQA Diamond rows (alongside MedXpertQA at −1.11 and MMLU-Pro) starred in Table 2 as evaluated but discarded candidates where Astra ultimately retained the original checkpoint. Across all 16 trajectories spanning both model scales, **6 of 16 trajectories retained the original weights** when candidate development improvements could not be reliably validated. This raises an urgent practical question for computational biologists and applied machine learning scientists: *where does WSP actually help on messy, high-dimensional scientific modeling tasks, and where does it fail?*

T-cell receptor–peptide–MHC (TCR–pMHC) binding prediction provides an ideal, high-stakes biological testbed for answering this question. Adaptive T-cell immunity hinges on the stereospecific recognition of short peptide epitopes cradled inside polymorphic MHC molecules by hypervariable TCR complementarity-determining regions (CDR1–3α/β) (Garcia et al., 1996). Accurate computational predictors would accelerate vaccine design and personalized cancer immunotherapy, yet recent independent benchmarks demonstrate severe generalization failure (Nielsen et al., 2024; Lu et al., 2026; Liao et al., 2026). In particular, Liao et al. (2026) evaluated eight prominent published models (ERGO (Springer et al., 2020), ERGO-II (Springer et al., 2021), NetTCR-2.0 (Montemurro et al., 2021), NetTCR-2.2 (Jensen & Nielsen, 2024), TITAN (Weber et al., 2021), EPACT (Zhang et al., 2024), PanPep (Gao et al., 2023), and SCEPTR (Nagano et al., 2025)) across three rigorously de-leaked test suites: TetTCR-SeqHD viral versus Type 1 Diabetes self-antigens (stripping 40–70% of test TCRs within Levenshtein distance ≤ 3 of training sets) (Ma et al., 2021), IMMREP23 seen versus unseen epitopes with lab-confirmed true negatives (Nielsen et al., 2024), and quantitative SARS-CoV-2 YLQPRTFLL single-amino-acid mutational Fingerprinting (Malone et al., 2026). While models reached moderate accuracy (∼0.50–0.67 macro pAUC_0.1_) on familiar viral or seen epitopes, **all eight dropped to near-random performance (∼0.50)** on unseen/self peptides and single-residue mutants (Fingerprinting pAUC_0.1_ 0.483–0.527; zero statistically significant global Spearman correlation; Table 1). The 8 models are likely performing poorly on unseen data because they predict binding primarily from single-input statistical cues (such as familiar viral peptide motifs, MHC allele labels, or training-set frequency) rather than true cross-interface recognition between the TCR and peptide. We refer to these cues as “shortcuts,” and each model has its own unique shortcut.

**Table 1.** Benchmark context from Liao et al. (2026) and local IMMREP23 reproduction across the eight reviewed TCR–pMHC models.

| **Model** | **Architecture Family** | **Params** | **FP pAUC<sub>0.1</sub>** | **FP ρ** | **IMMREP23 Seen** | **IMMREP23 Unseen** |
|---|---|---|---|---|---|---|
| **ERGO** | Concat. MLP + LSTM | 6.56M | 0.527 | 0.00 | 0.655 | 0.517 |
| **ERGO-II** | Multi-feature MLP + AE/LSTM | 4.04M | 0.496 | 0.06 | 0.595 | 0.498 |
| **NetTCR-2.0\*** | Shallow 1D-CNN | — | 0.520 | −0.04 | — (web server only) | — (web server only) |
| **NetTCR-2.2** | 20-fold multi-CNN | 1.85M | 0.503 | 0.03 | 0.623 | 0.529 |
| **TITAN** | SMILES cross-attn. | 15.51M | 0.483 | −0.17 | 0.572 | 0.520 |
| **EPACT (clf)** | Dual-PLM + MLP | 34.31M | 0.519 | 0.10 | 0.659 | 0.500 |
| **PanPep** | Meta-learning NTM | 5.93K | 0.515 | 0.11 | 0.515 | 0.505 |
| **SCEPTR (Sanity Check)** | TCR-only Transf. | 153.7K | 0.506 | 0.10 | 0.716 | 0.500 |

*Note:* FP pAUC<sub>0.1</sub> and global Spearman ρ are verbatim values from Liao et al. (2026), Fig. 1c–d (random chance = 0.500; zero models show significant global ρ). IMMREP23 Seen (13 epitopes) and Unseen (7 epitopes) columns report our local Full-20 baseline reproduction across all 3,484 unfiltered public IMMREP23 pairs on the 7 publicly downloadable checkpoints. See Section 4.1 for why local Seen ordering differs from Liao et al. (model-specific de-leaking and SCEPTR reference retrieval) and Section 4.2 for EPACT checkpoint and PanPep parameter specifications. \*NetTCR-2.0 provides pre-trained evaluation via the DTU web server but does not release downloadable weight checkpoint files for direct inspection.

Why do published TCR–pMHC models fail on unseen epitopes, and can weight-space approaches diagnose, repair, or replace them? We designed a three-pillar empirical study evaluating three concrete instantiations across the WSP spectrum (Figure 1): **(1) Weight-Space Reading (Strict-Blind Model Auditing)** tests whether isolated LLM weight inspection can reverse-engineer hidden shortcuts and structural defects across all 7 models with publicly downloadable pretrained checkpoints (NetTCR-2.0 offers pre-trained evaluation via the DTU web server but does not distribute downloadable weight checkpoint files for direct inspection, and is therefore excluded); **(2) Audit-Guided Spectral Editing (Fixed-Primitive Surgical Patching)** tests whether localized, gradient-free linear-algebraic excision of verified shortcut subspaces improves unseen-epitope generalization on a sealed Locked-14 split of IMMREP23 relative to exact Frobenius-matched random and shrinkage controls; and **(3) Biophysics-Compiled Priors (Hand-Compiled 1D Weight Writing)** tests whether hand-compiling explicit 1D biophysical interaction potentials directly into a bilinear architecture, with or without subsequent fine-tuning, can recognize complex unseen TCR–pMHC patterns. Together, these three experiments define a clear, evidence-based guideline for the scientific community: **strict-blind WSP reading is remarkably valuable for auditing and compressing biological models,** whereas audit-guided low-rank spectral editing does not rescue pretrained generalization and hand-compiled 1D sequence weights do not synthesize complex biological pattern recognition.

**Figure 1.**
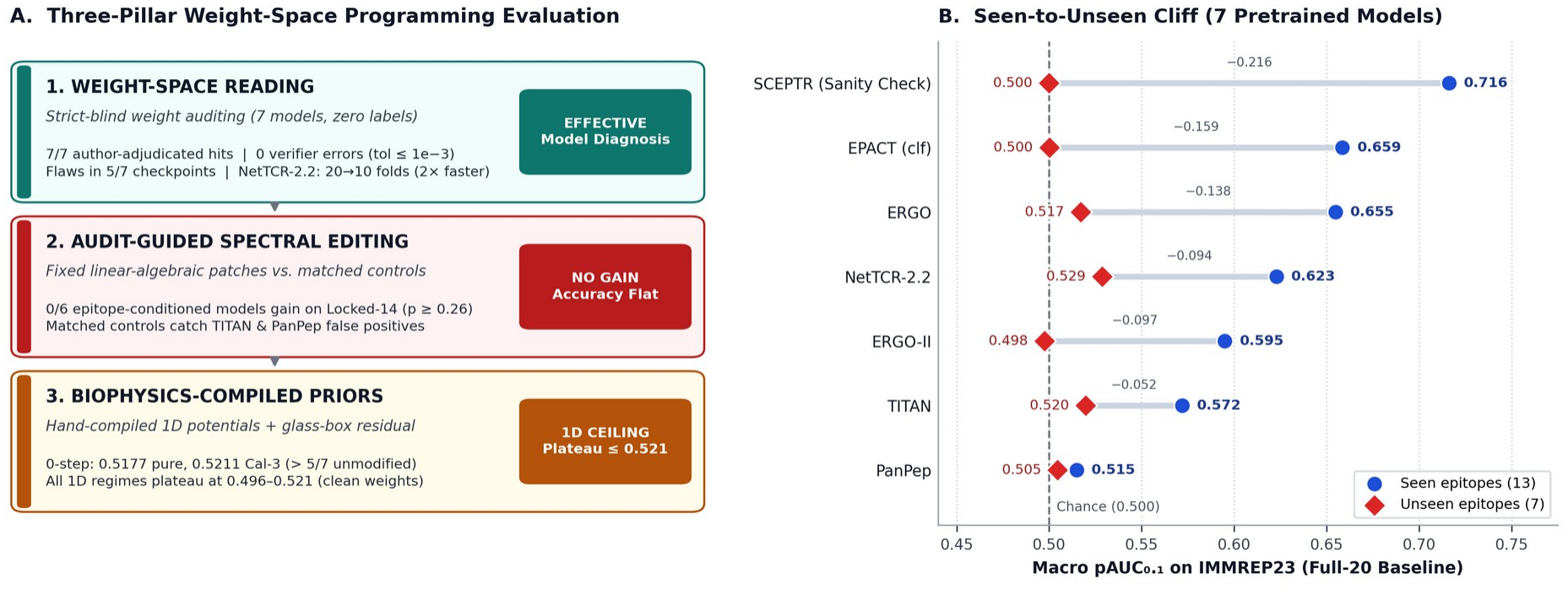
Three-pillar Weight-Space Programming evaluation and the TCR–pMHC unseen-epitope generalization cliff. **(A)** Summary of the three paradigms evaluated in this study: strict-blind weight reading (effective for diagnosis and compression), audit-guided spectral editing via fixed linear-algebraic primitives (0/6 epitope-conditioned models gain on unseen epitopes), and hand-compiled 1D biophysical priors (0.5177 pure zero-shot, 0.5211 with 3-scalar Cal-6 calibration; 1D sequence plateau at 0.496–0.521). **(B)** Baseline macro pAUC_0.1_ on IMMREP23 (Full-20: 13 seen vs. 7 unseen epitopes) across all seven published pretrained checkpoints, illustrating the universal drop toward chance (0.500) under epitope shift. SCEPTR lacks an epitope encoder and serves as a TCR-only sanity check.

## 2. Results

### 2.1 Weight-Space Reading Excels at Model Diagnosis and Compression

To evaluate whether LLM-assisted weight reading can diagnose real biological models without confirmation bias, we exported all seven publicly available pretrained checkpoints (ERGO, ERGO-II, NetTCR-2.2, EPACT, PanPep, TITAN, and TCR-only SCEPTR) into anonymized safetensors bundles (model_A through model_G, tensors renamed T0_weight..Tk_weight, contiguous modality column blocks labeled slice_0..slice_k). Seven isolated auditing sessions received identical generic prompts (Box 1; Section 4.2) alongside a blind_manifest.json listing curated primary_targets and anonymous column partitions (slice_0..slice_k), with **zero model names, zero biological feature labels, and zero benchmark metrics** (Strict-Blind Pass 1). Pass 1 outputs were strictly mathematical and locked before Pass 2, where biological feature names were mapped onto slice_0..slice_k and failure-guided patch targets were ranked. Every reported tensor index, singular value, cosine similarity, effective rank (erank), and modality energy ratio (MER) was independently recomputed from the raw weight files by a deterministic Python verifier (tolerance ≤ 10^−3^).

Across **all 7 models**, strict-blind reading pinpointed the dominant structural anomaly purely from numerical weight geometry, with **0 verification failures** across 76 Pass 1 anomaly claims and 21 Pass 2 patch targets (Table 2). More strikingly, strict-blind reading uncovered **previously unreported structural flaws in 5 of 7 checkpoints** (ERGO, ERGO-II, NetTCR-2.2, EPACT, and TITAN) that standard single-layer diagnostics missed (Figure 2; see Section 4.2 for Pass 1 adjudication against pre-unsealing Phase 2 diagnostics, causal confirmation scope, and why SCEPTR and PanPep are excluded from the 5/7 flaw count). In the case summaries below, biological names in parentheses denote post-hoc Pass 2 mapping applied to the strictly numerical Pass 1 slice_k findings:

**• ERGO (model_D): Destructive TCR cancellation hidden behind balanced first-layer norms (Figure 2A)**. At the hidden layer T2_weight (500 × 1,000), raw Frobenius energy appears nearly balanced (57.3% slice_0 [CDR3β], 42.7% slice_1 [peptide]; single-layer cross-modal interaction index CMII = 0.981). The blind auditor noticed extreme bimodality in readout T19_weight (Pearson kurtosis = 1.29, excess −1.71; empty gap [−0.195, +0.079] splitting 255 negative and 245 positive neurons, correlated at *r* = 0.9418 with T13_bias). Composing T19 @ T2 revealed that the two hidden-neuron groups encode nearly the same slice_0 direction (cos = +0.81), yet T19 reads them out with opposite signs, so their contributions destructively cancel (composed cos = −0.7991). This cancellation collapses slice_0 to **18.3%** of linear readout while funneling **81.68%** onto slice_1 (95.49% within the top 10 singular directions; 47.28% of the 500-parameter readout vector’s squared norm, ||T19_weight||_2_^2^, aligns onto four peptide singular vectors [5, 9, 7, 1]).
**• NetTCR-2.2 (model_E): Half-rank 20-fold ensemble collapse and bit-identical duplicate folds (Figure 2B)**. Unfolding the stacked dense fusion tensor T482_weight (20 × 64 × 560) across its 20 ensemble slots exposed an abrupt singular-value cliff after mode 10 (*s*_10_ = 83.6 → *s*_11_ = 10.7; *s*_20_ = 2.58 × 10^−14^; erank = 9.023). Pairwise cosine analysis uncovered **10 near-duplicate twin pairs** (cos = 0.9745–1.0000), including **bit-for-bit identical checkpoints at slots 3 and 16** (published folds t.0.v.3 and t.3.v.1). Simultaneously, composing T1166 @ T482 showed that slice_0 (peptide) captures **72.64%** of linear readout via one conserved all-same-sign DC mode (|cos(*u*_1_, *w*_out_)| = 0.7105), starving hypervariable CDR3α+β to **7.53%**. On live IMMREP23 inference, folds t.0.v.3 and t.3.v.1 produced identically zero prediction difference (max|pred_3_ – pred_16_| = 0.00). Pruning the 10 duplicate twin folds (**20 → 10 models**) **halves inference compute**, preserves ensemble epistemic spread (0.08328 → 0.08297), and yields statistically indistinguishable accuracy across splits: deduplication shifted Cal-6 Unseen by −0.0111 and Locked-14 Unseen by +0.0088 (from unrounded 0.52036 → 0.52915; Locked-14 Seen +0.0007; Full-20 Unseen 0.5286 → 0.5317), a sign flip of comparable magnitude across two disjoint splits confirming that both shifts reflect sampling noise within our < 0.015 resolution limit rather than a true accuracy change. This delivers an immediate, risk-free engineering win from WSP diagnosis.
**• EPACT (model_A): Graph-free wiring reconstruction, rank-10 two-tower lock, and dual-head disconnect (Figure 2C)**. Without network graph metadata, the blind auditor matched singular-vector overlaps across unlabeled 512 × 512 matrices to reconstruct both dual-PLM projector towers (T3 → T47 [tcr_projector] and T38 → T35 [epi_projector]). It discovered that T47 (erank = 125.0 vs. 244–309 in peer layers) locks **97.62%** of its top-10 left subspace onto T35, collapsing the composed cross-stream bilinear operator T3^T^ T47^T^ T35 T38 to **erank = 7.772 (99.87% of energy in 10 viral-anchor modes)**. Separately, the published classification head (T18 @ T1 = clf.3 @ clf.0) bypasses both projectors entirely, assigning **79.78%** of linear readout to tcr_coembedding while destructively canceling pmhc_coembedding (cos = −0.9072). Consistent with this diagnosis, raw cosine Similarity (0.5114) slightly outperformed clf Pred (0.5031) on Locked-14 Unseen.
**• ERGO-II (model_G): Categorical metadata hijack, 1.30% CDR3 readout, and dead V/J tables (Figure 2D)**. Adding CDR3α plus six auxiliary categorical inputs (Vα, Vβ, Jα, Jβ, MHC, and tcell_type) to the original ERGO model degraded both IMMREP23 Seen (0.6548 → 0.5949) and Unseen (0.5170 → 0.4976). Blind reading explained why: in fusion layer T16_weight (hidden_layer2.weight), auxiliary slices (MHC, V/J genes, tcell_type) consume 53.90% of Frobenius energy and peptide consumes 39.40%, squeezing CDR3β + CDR3α (21.0% of input dimensions) down to **6.70% MER and 1.30% of composed T38 @ T16 linear readout**. Meanwhile, mhc_allele hijacks **49.05%** of linear readout in T16, the 1D tcell_type indicator reaches **49.38×** raw (**183.8×** readout-weighted) dimension-normalized energy in the β-only head T11 (and 7.24× raw / 24.8× readout-weighted in the αβ head T16), and upstream lookup tables contain **36.0% (77/214)** identically zero V-gene rows and **23.6% (17/72)** zero J-gene rows.
**• Remaining three checkpoints (PanPep, TITAN, and SCEPTR):** In PanPep (model_F), blind auditing exposed rank-1 collapse in the Neural Turing Machine memory bank (ntm.content_memory erank = 1.0091, pairwise cosines 0.9954–0.9986), a **4.58×** norm spike at the [224:256] peptide–TCR concatenation seam concentrated entirely in Vt[0], and 5/16 Conv2D channels at float32 subnormal zero (5.6 × 10^−45^). In TITAN (model_B), blind reading found **80.2% (458/571)** identically zero SMILES vocabulary embeddings, **100%** dead tcr_conv2, rank-1 tcr_conv1, **all 16 cross-attention blocks dead or collapsed to erank 1.00–1.74**, and **82.1%** dead columns in dense_0, consistent with its lowest single-amino-acid mutational Fingerprinting score (0.483), although TITAN simultaneously achieved the second-highest Locked-14 Unseen score (0.5219, highest among non-ERGO models), indicating that sparse collapse alone does not uniformly determine rank order across near-chance unseen benchmarks. In TCR-only sanity check SCEPTR (model_C), the auditor independently flagged 6 cdr_compartment columns absorbing **49.27%** of initial projection energy (70.82% in germline CDR1/2) and Layer-0 Q^T^K rank-3.23 routing.

**Table 2.**
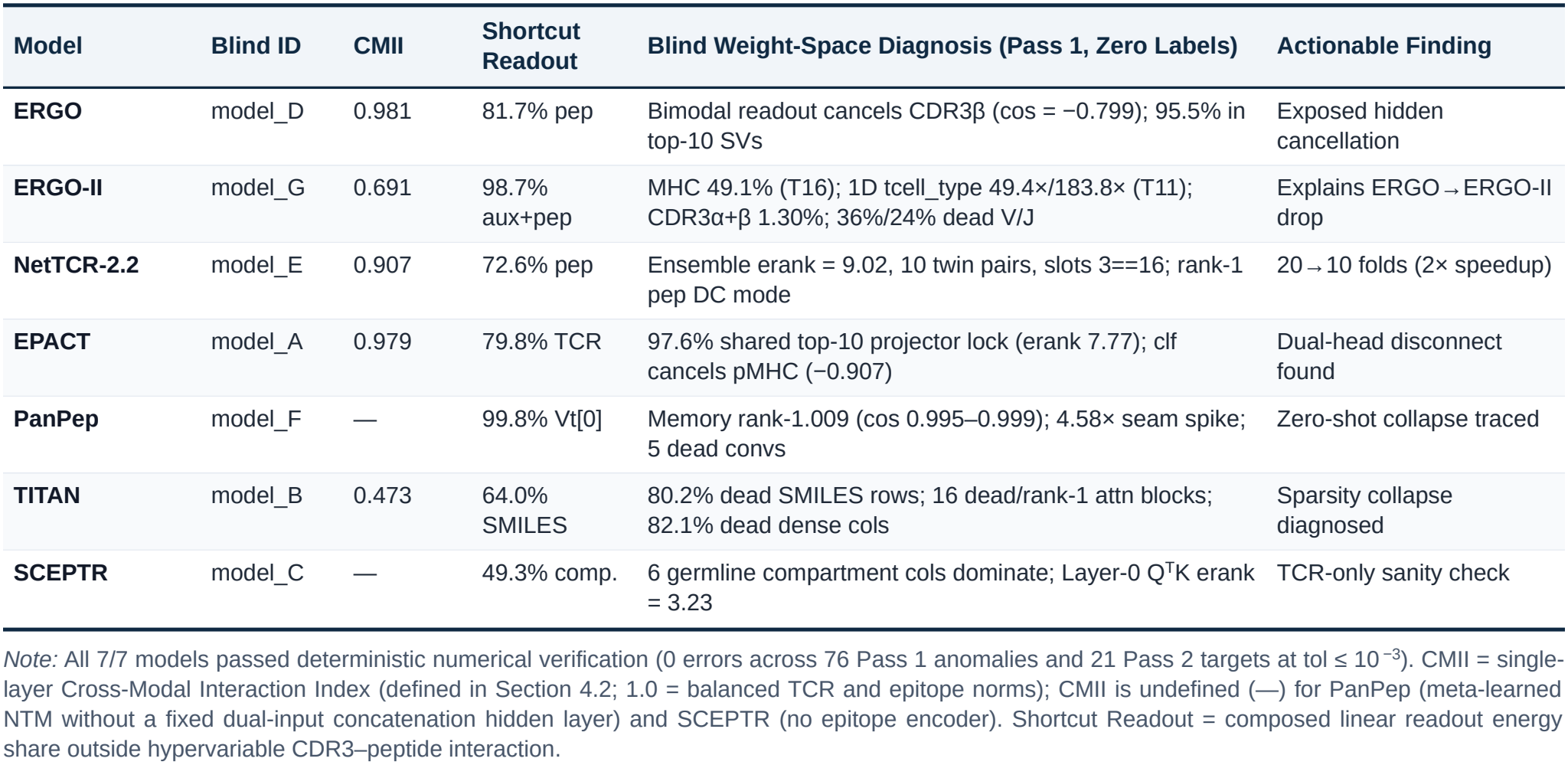
Strict-blind weight-space reading scorecard across all seven published pretrained TCR–pMHC checkpoints.

**Figure 2.**
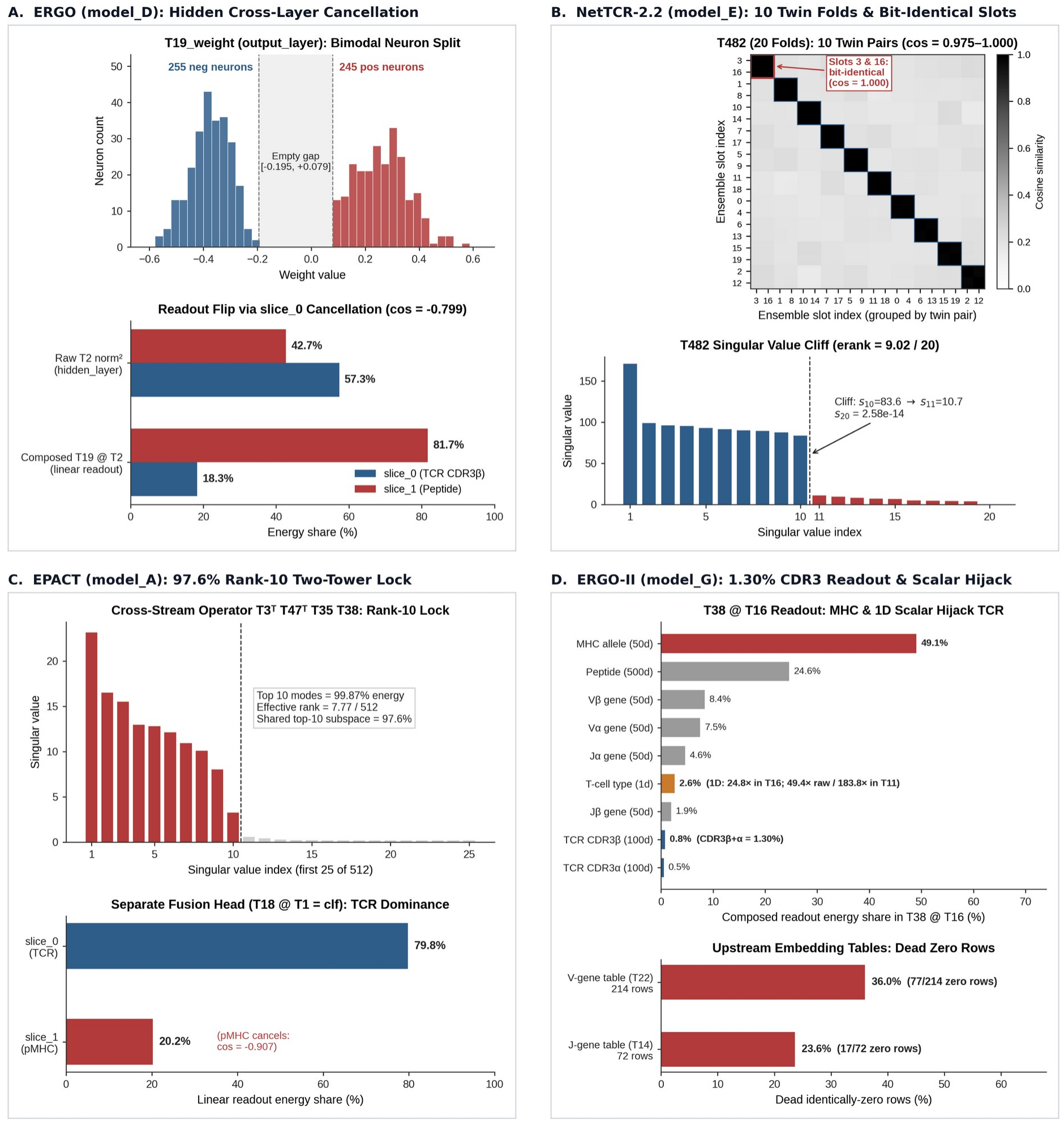
Strict-blind weight-space diagnoses across four pretrained TCR–pMHC models. Every anomaly was first identified numerically in Pass 1 from anonymized weight matrices (T0..Tk, slice_0..slice_k) with zero biological labels or benchmark scores and verified deterministically against raw checkpoints (tolerance ≤ 10^−3^); biological feature names shown in panel labels (CDR3β, pMHC, MHC, tcell_type) reflect post-hoc Pass 2 mapping. **(A)** ERGO: bimodal T19 readout cancels CDR3β (cos = −0.799) and flips linear readout to 81.7% peptide. **(B)** NetTCR-2.2: 20-fold ensemble collapses to erank = 9.02 with 10 near-duplicate twin pairs and bit-identical slots 3 and 16. **(C)** EPACT: cross-stream bilinear operator locks 99.87% of energy into 10 shared modes ( erank = 7.77), while the separate clf head cancels pMHC (cos = −0.907). **(D)** ERGO-II: MHC (49.1%) and 1D tcell_type starve CDR3α+β to 1.30% readout alongside 36.0% dead V-gene and 23.6% dead J-gene rows.

### 2.2 Audit-Guided Spectral Editing Fails to Improve Pretrained Accuracy

Having verified shortcut subspaces in every model, we next tested the central editing hypothesis: *were those high-norm shortcuts merely masking latent, generalizable biophysical circuits that fixed, gradient-free linear-algebraic excision could unlock?* To prevent any selection bias, we partitioned IMMREP23 (3,484 pairs, 20 epitopes) into a strictly epitope-disjoint calibration split (Cal-6: 4 seen + 2 unseen epitopes, 992 pairs) used exclusively for hyperparameter tuning and guardrails, and an untouched final evaluation split (Locked-14: 9 seen + 5 unseen epitopes, 2,492 pairs) scored once. Across all 7 checkpoints (8 prediction heads, evaluating both EPACT-clf and EPACT-sim), we applied localized spectral and rank-k edits (orthogonal_projection, spectral_whitening, channel_rebalance, and component_prune_or_temp) spanning only **0.0002%–0.40%** of effective subspace degrees of freedom. Every locked patch was evaluated against two exact **Frobenius-matched controls** (max|frob_err| < 5 × 10^−8^): 5-seed Random-Subspace perturbations of identical norm on the exact same target tensor, and Uniform L2 Shrinkage of identical norm.

The outcome is an unambiguous negative result: **0 of the 6 epitope-conditioned models achieved statistically significant Locked-14 Unseen improvement** (5 of those 6 received a locked edit that measurably shifted pair rankings, while SCEPTR serves as a constant-output TCR-only sanity check; Figure 3, Table 3). Every non-degenerate 95% paired bootstrap confidence interval (1,000 class-stratified resamples) spans zero, and every two-sided *p*-value versus Frobenius-matched random controls satisfies *p* ≥ 0.262. Absolute Locked-14 Unseen pAUC_0.1_ remained flat near chance across all edited models (0.4985–0.5301). In NetTCR-2.2, every guardrail-passing edit to the 20-fold dense fusion layer degraded Cal-6 Unseen (−0.0185 to −0.0430), while 10-fold deduplication was evaluated as a separate compression ablation (and scored −0.0111 on Cal-6 Unseen, so it was not selected as a generalization patch). Consequently, Cal-6 selected the mildest surviving candidate (P3_convk9_sc50, scaling 4 single-fold k=9 peptide filters and 4 coupled dense columns by 0.5× in fold t.0.v.1), which slightly shifted raw probabilities (Full-20 pred_mean 0.16150 → 0.16146) without altering any 20-fold ensemble ranking (+0.0000 Seen and Unseen, degenerate [+0.000, +0.000] CI), whereas distributing the same Frobenius norm (ΔF = 5.88) across full tensors in the Random and Shrinkage controls perturbed rankings (+0.0004 and +0.0015). To assign a single deterministic outcome label per row in Table 3, we classify each head into three mutually exclusive cases: **Case 1** (genuine spectral-edit gain significantly beating both baseline and norm-matched controls while preserving Seen accuracy), **Case 2** (positive point shift WSP Δ ≥ +0.003, non-significant, matched or exceeded by a norm-matched control, max(Rand Δ, Shrk Δ) ≥ WSP Δ, indicating generic regularization rather than shortcut removal), and **Case 3** (null or noise unseen shift not meeting Case 1 or Case 2).

**Figure 3.**
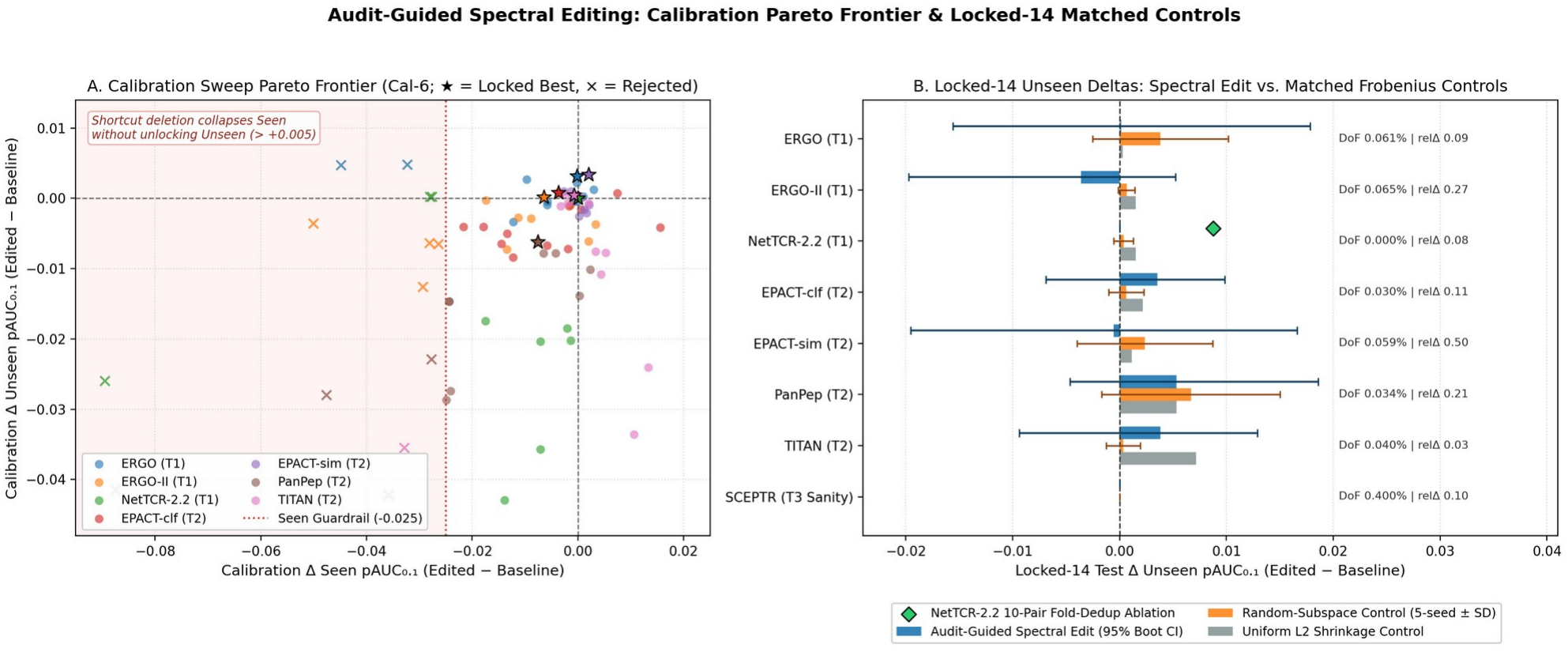
Audit-guided spectral editing yields 0 of 6 epitope-conditioned models with significant Locked-14 Unseen gains. **(A)** Cal-6 hyperparameter sweep Pareto frontier (Calibration Δ Seen vs. Calibration Δ Unseen), showing that aggressive shortcut deletion collapses Seen accuracy without unlocking Unseen gains (★ = locked patch selected on Cal-6; × = guardrail-rejected candidates). **(B)** Single-pass Locked-14 Unseen Δ pAUC_0.1_ (with 95% paired bootstrap CIs for the spectral edit vs. 5-seed ± SD for the random control, plus effective subspace DoF) across all seven pretrained models (eight heads: 6 epitope-conditioned models plus constant-output SCEPTR sanity check) versus exact Frobenius-matched 5-seed Random-Subspace and Uniform L2 Shrinkage controls (err < 5 × 10^−8^). Every non-degenerate spectral-edit confidence interval crosses zero (all *p* ≥ 0.26); Shrinkage beats the spectral edit on TITAN (+0.0071 vs. +0.0038) and Random beats it on PanPep (+0.0067 vs. +0.0054), while NetTCR-2.2 10-fold deduplication (diamond) halves inference compute at statistically indistinguishable accuracy (observed +0.0088 Unseen shift, 0.52036 → 0.52915). Model suffixes (T1, T2, T3 Sanity) denote audit priority tiers: T1 = compact concatenation/CNN heads, T2 = cross-attention/dual-PLM/NTM architectures, and T3 Sanity = TCR-only sanity check.

**Table 3.** Single-pass Locked-14 IMMREP23 results for audit-guided spectral editing versus exact Frobenius-matched controls.

| **Model** | **Edit DoF** | **Seen Δ** | **Unseen Base → Edit (Δ [95% CI])** | **Rand Δ** | **Shrk Δ** | **Edit−Rand (p)** | **Outcome** |
|---|---|---|---|---|---|---|---|
| **ERGO** | 0.061% | −0.0023 | 0.5299 → 0.5301 (+0.0002 [−0.016, +0.018]) | +0.0038 | +0.0003 | −0.0037 (0.674) | Case 3 (Noise) |
| **ERGO-II** | 0.065% | −0.0246 | 0.5021 → 0.4985 (−0.0036 [−0.020, +0.005]) | +0.0007 | +0.0015 | −0.0043 (0.262) | Case 3 (Seen drop) |
| **NetTCR-2.2** | 0.0002% | +0.0000 | 0.5204 → 0.5204 (+0.0000 [+0.000, +0.000]) | +0.0004 | +0.0015 | −0.0004 (0.904) | Case 3 (Rank-inv.*) |
| **EPACT-clf** | 0.030% | +0.0003 | 0.5031 → 0.5066 (+0.0035 [−0.007, +0.010]) | +0.0006 | +0.0022 | +0.0029 (0.654) | Case 3 (Noise) |
| **EPACT-sim** | 0.059% | +0.0011 | 0.5114 → 0.5109 (−0.0006 [−0.020, +0.017]) | +0.0024 | +0.0011 | −0.0029 (0.714) | Case 3 (Noise) |
| **PanPep** | 0.034% | −0.0017 | 0.4972 → 0.5026 (+0.0054 [−0.005, +0.019]) | +0.0067 | +0.0054 | −0.0013 (0.602) | Case 2 (Ctrl ≥ Edit) |
| **TITAN** | 0.040% | +0.0019 | 0.5219 → 0.5257 (+0.0038 [−0.009, +0.013]) | +0.0004 | +0.0071 | +0.0035 (0.642) | Case 2 (Shrk > Edit) |
| **SCEPTR (Sanity Check)** | 0.400% | +0.0005 | 0.5000 → 0.5000 (+0.0000 [+0.000, +0.000]) | +0.0000 | +0.0000 | +0.0000 (1.000) | TCR-only sanity (const.) |

*Note:* Locked-14 comprises 9 Seen epitopes (1,732 pairs) and 5 Unseen epitopes (760 pairs). Rand Δ = mean of 5 Frobenius-matched Random-Subspace seeds; Shrk Δ = Frobenius-matched Uniform L2 Shrinkage (max\|frob\_err\| < 5 × 10<sup>−8</sup>). All deltas and Edit−Rand differences are computed from unrounded values prior to 4-decimal rounding, so displayed columns can differ by 0.0001. Two-sided uncorrected p-values from 1,000 class-stratified paired bootstrap resamples; [+0.000, +0.000] intervals for NetTCR-2.2 (single-fold P3\_convk9\_sc50 edit leaving 20-fold rankings invariant) and SCEPTR (constant 0.0 score without VDJdb binders) are degenerate exact-zero shifts. Outcome rule: Case 1 = significant gain beating baseline and controls while preserving Seen; Case 2 = positive point shift ≥ +0.003 matched or exceeded by a control (max(Rand Δ, Shrk Δ) ≥ Edit Δ); Case 3 = null or noise unseen shift. \*Pruning NetTCR-2.2's 10 blind-identified duplicate folds (20→10) cuts compute 2× at statistically indistinguishable accuracy (observed Locked Seen +0.0007 and Locked Unseen +0.0088 from unrounded 0.52036 → 0.52915).

Critically, our matched controls prevented two would-be false positives (Case 2). On TITAN, spectral whitening of tcr_blosum_raw nudged Locked-14 Unseen by +0.0038 (0.5219 → 0.5257, *p* = 0.642), yet **Uniform L2 Shrinkage of identical Frobenius norm achieved nearly double the gain (+0.0071)**, pointing to generic logit regularization rather than shortcut removal (Case 2). Similarly, on PanPep, attenuating the 4.58× concatenation seam yielded +0.0054 (0.4972 → 0.5026), which exactly matched Uniform Shrinkage (+0.0054) and trailed 5-seed Random-Subspace edits (+0.0067, *p* = 0.602; Case 2). On EPACT-clf, the locked spectral edit was the only candidate to numerically outperform both Frobenius-matched controls (+0.0035 vs. Random +0.0006 and Shrinkage +0.0022; Edit−Rand = +0.0029), yet it remains Case 3 (Noise) because its 95% CI ([−0.007, +0.010]) spans zero (*p* = 0.654) and the shift falls well below our < 0.015 pAUC_0.1_ power limit. On EPACT-sim, breaking the 97.6%-locked rank-10 projector bottleneck lifted Cal-6 slightly (+0.0034) but failed on Locked-14 (−0.0006, trailing both Random +0.0024 and Shrinkage +0.0011), confirming that frozen pre-projector embeddings lack unseen cross-interface signal. Because SCEPTR encodes TCRs only and scores each pair by top-5 cosine similarity to VDJdb reference binders for the target epitope, unseen epitopes with no reference binders receive an identical constant score (0.0) across all pairs, yielding exact **0.5000** unseen pAUC_0.1_ across baseline, spectral edit, all 5 random seeds, and shrinkage; thus SCEPTR serves strictly as a TCR-only sanity check rather than a test of whether patching can move unseen performance.

Crucially, surgical weight patching provided **direct live causal validation of our blind weight diagnoses** (Figure 4). In ERGO-II, damping just five verified peptide singular vectors (P1_pep_lam05, 0.065% subspace DoF) sharply degraded memorized seen viral epitopes, dropping GILGFVFTL by **−0.112** and QIKVRVDMV by **−0.070** (Locked-14 Seen −0.0246, sitting right at the −0.025 Cal-6 Seen guardrail boundary defined in Section 4.3), while unseen-epitope shifts remained small (−0.015 to +0.002; Locked-14 Unseen −0.0036). Stronger ablation (λ = 1.0) similarly collapsed Cal-6 Seen performance by **−0.0875** in NetTCR-2.2 and **−0.0448** in ERGO without uncovering transferable unseen accuracy. Together, strict-blind auditing and surgical patching falsify the ‘hidden latent generalizer’ hypothesis across all major sequence architecture families: the diagnosed shortcuts were not suppressing a latent biological recognizer, they *were* the primary predictive mechanism themselves.

**Figure 4.**
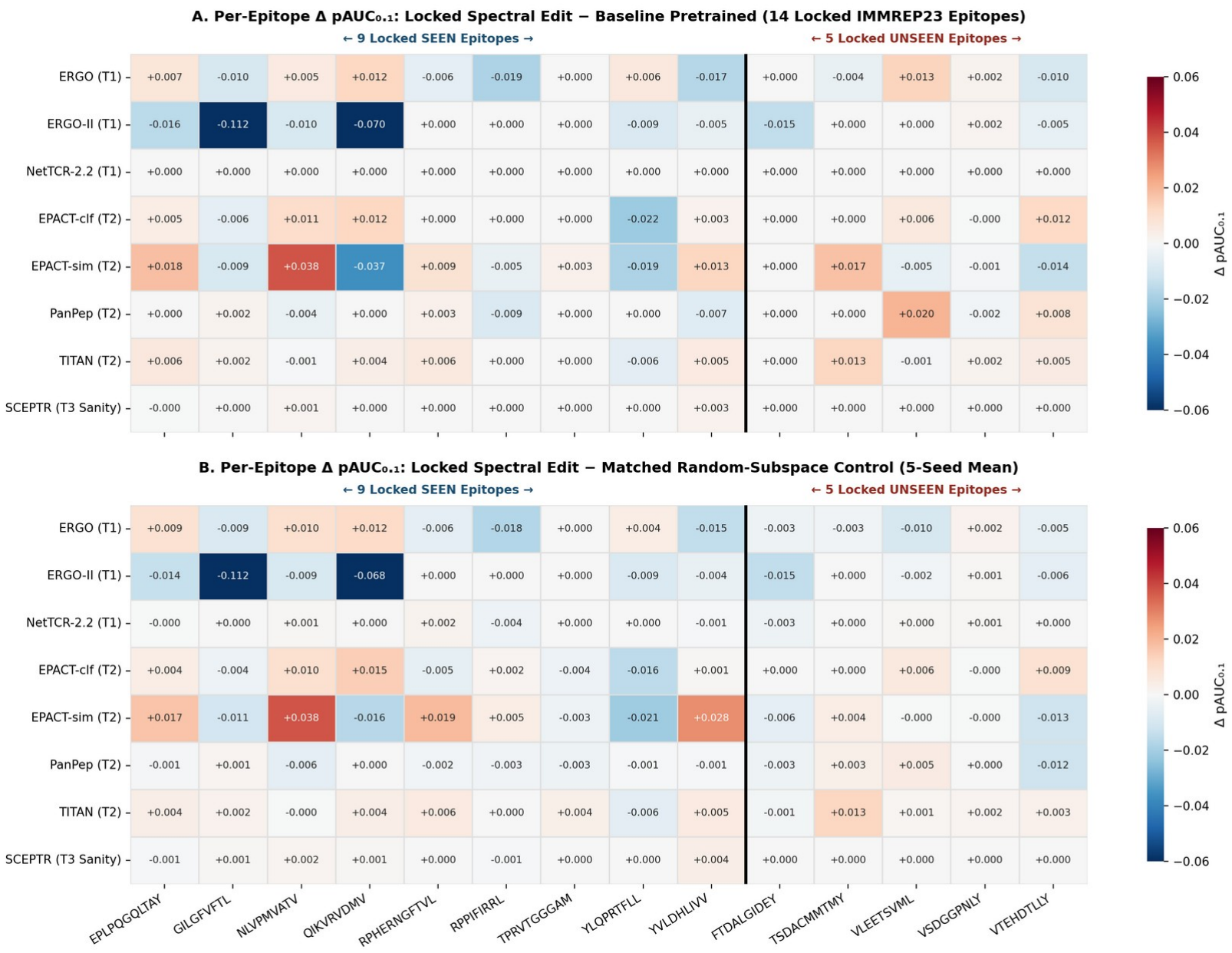
Live per-epitope causal confirmation of blind weight diagnoses. Per-epitope Δ pAUC_0.1_ across the 9 Seen and 5 Unseen epitopes of Locked-14 IMMREP23 after applying each model’s locked spectral edit relative to baseline pretrained (Panel A) and relative to the 5-seed Frobenius-matched Random-Subspace control (Panel B). In ERGO-II, damping the five shortcut peptide directions identified blindly during weight auditing drops memorized viral epitopes GILGFVFTL (−0.112) and QIKVRVDMV (−0.070) while producing only small unseen shifts (−0.015 on FTDALGIDEY, −0.005 to +0.002 across the other four), directly confirming that the removed subspace encoded viral memorization rather than masked generalizable binding rules. Model suffixes ( T1, T2, T3 Sanity) follow Figure 3 (T1 = compact concatenation/CNN heads, T2 = cross-attention/dual-PLM/NTM architectures, T3 Sanity = TCR-only sanity check).

### 2.3 Biophysics-Compiled 1D Priors Cannot Synthesize Complex Biological Recognition

Could hand-compiling domain knowledge directly into weights from scratch (analogous to Takehi et al. (2026)’s handwritten MinAtar Breakout policy) succeed where audit-guided spectral editing failed? To test this cleanly, we constructed GlassBoxTCRpMHC, a compact 1,206-parameter bilinear interaction network whose architecture forbids single-modality marginal shortcuts (s_biophys(0, P, M) = 0 and s_biophys(T, 0, 0) = 0 identically for any peptide *P* and MHC *M*, verified to exact 0.0, giving peptide-only AUROC = 0.5000), while still permitting a peptide-independent germline TCR × MHC pathway via the *w*_mhc_ branch (s_biophys(T, 0, M) ≠ 0). The binding score combines pairwise cross-interface energies under a multiplicative peptide-anchor gate:

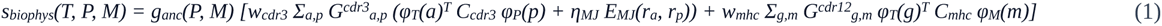

Rather than random initialization, we **hand-compiled** all 1,206 parameters directly from structural immunology and protein chemistry (Table 5): (i) symmetric 8 × 8 physicochemical residue interaction tensors *C*_cdr3_ and *C*_mhc_ encoding opposite-charge salt bridges, hydrophobic packing, aromatic stacking, steric clash penalties, hydrogen-bond donor–acceptor complementarity, polarity, and backbone flexibility; (ii) the fixed 20 × 20 empirical Miyazawa–Jernigan residue–residue contact energy matrix *E*_MJ_ (Miyazawa & Jernigan, 1996) weighted by η_MJ_ inside the CDR3–peptide branch (active at η_MJ_ = 0.5 in pure zero-shot and zeroed out by Cal-3 scalar tuning); (iii) canonical IMGT-to-peptide spatial contact maps *G*^cdr3^ (routing CDR3α toward N-terminal and CDR3β toward C-terminal central solvent-exposed peptide positions P4–P6 with 153.4× bulge-to-anchor emphasis, COM(3α) = 3.72 < COM(3β) = 5.46, erank = 4.47) and *G*^cdr12^ (routing germline CDR1/2 onto MHC α1/α2 helices, erank = 14.06); and (iv) a multiplicative peptide-anchor/MHC-pocket gate *g*_anc_(*P*, *M*) = 0.5 + σ(γ_0_ + *E*_anc_(*P*, *M*)) ∈ (0.5, 1.5) acting on P2 and P_Ω_ versus B- and F-pocket residues. Because *g*_anc_(*P*, *M*) is constant for fixed (*P*, *M*), it is evaluation-inert under per-epitope macro pAUC_0.1_ for Regime 1 and all reported evaluations; it affects only cross-epitope score comparability and the training loss in Regimes 2 and 3. Moreover, because *g*_anc_(*P*, *M*) is a pure peptide×MHC marginal multiplier, under pooled cross-epitope scoring it would act as an epitope/HLA prior, so our zero-shortcut guarantee holds strictly under per-epitope evaluation. We evaluated three regimes against three 5-seed matched controls: **Regime 1: Compiled Prior** (0 gradient steps: Zero-Shot and Cal-3, where only the three branch scalars (*w*_cdr3_, *w*_mhc_, η_MJ_) are tuned on Cal-6 while γ_0_ = 0 remains fixed), **Regime 2: Compiled Warm-Start** (fine-tuned across 5 seeds on strictly de-leaked VDJdb (Shugay et al., 2018)), and **Regime 3: Frozen Prior + Residual** (frozen compiled prior plus a trainable 3,232-parameter rank-4 bilinear dipeptide residual), compared with **Control A** (Random-Init Bilinear), **Control B** (Frobenius-matched Shuffled-Biophysics), and **Control C** (Concat-MLP on identical features and de-leaked data).

Hand-compiled 1D biophysical priors revealed a clear sequence-level ceiling (Figure 5, Table 4). Three quantitative findings stand out:

**• Compiled 1D biophysics exceeds 4/7 pretrained models with zero data and 5/7 unmodified checkpoints (including TCR-only SCEPTR and published 20-fold NetTCR-2.2 before fold deduplication) after 3-scalar calibration (0 gradient steps):** Without a single training pair, calibration step, or gradient update, Regime 1: Compiled Prior (Zero-Shot) reached **0.5177** [0.4918, 0.5567] on Locked-14 Unseen, numerically exceeding 4 of 7 pretrained models (PanPep 0.4972, SCEPTR 0.5000, ERGO-II 0.5021, and both EPACT heads at 0.5031/0.5114). Tuning only (*w*_cdr3_, *w*_mhc_, η_MJ_) on Cal-6 (Regime 1: Compiled Prior (Cal-3), zero gradient steps; selected values 0.5, 0.25, 0.0) reached **0.5211** [0.4931, 0.5588]. Notably, Cal-3 selected η_MJ_ = 0.0, zeroing out the empirical Miyazawa–Jernigan term entirely, so the 0.5177 pure zero-shot and 0.5211 Cal-3 configurations differ in whether *E*_MJ_ is active at all. Either the 20 × 20 Miyazawa–Jernigan potential adds no incremental unseen signal beyond the 8-channel physicochemical matrix at 1D sequence resolution (consistent with *E*_MJ_ alone scoring 0.5042 [0.4866, 0.5355] on Locked-14 Unseen), or Cal-6 (992 pairs, 306 unseen) is too small to reliably tune the two rank-relevant branch ratios (*w*_mhc_/*w*_cdr3_ and η_MJ_; overall scale *w*_cdr3_ > 0 is invariant under per-epitope rank-based pAUC_0.1_). Counted over distinct published models (not prediction heads, since EPACT contributes both EPACT-clf and EPACT-sim), Regime 1 (Cal-3) exceeded 5 of 7 unmodified checkpoints (PanPep, SCEPTR, ERGO-II, EPACT-clf/EPACT-sim, and unmodified 20-fold NetTCR-2.2 at 0.5204), remained statistically indistinguishable from TITAN (0.5219) within its 95% CI rather than numerically matching or exceeding it, and trailed deduplicated 10-fold NetTCR-2.2 (0.52915) and the top legacy baseline (ERGO, 0.5299, difference −0.0088, *p* = 0.684). It trended +0.0191 above zero-shot Shuffled-Biophysics (0.5020, *p* = 0.314) and +0.0106 above Random-Init (0.5105, *p* = 0.574), though non-significantly at *p* < 0.05. To verify that these scores are not driven by the peptide-free germline CDR1/2 × MHC branch (*w*_mhc_ = 0.25), we ablated *w*_mhc_ = 0 on Locked-14 Unseen: Regime 1 (Zero-Shot) moved only from 0.5177 to **0.5166** [0.4914, 0.5536] and Regime 1 (Cal-3) moved from 0.5211 to **0.5179** [0.4926, 0.5589] (still numerically exceeding 4 of 7 published models), whereas the complementary peptide-zeroed ablation (*s*_biophys_(*T*, 0, *M*), identically *w*_cdr3_ = 0) dropped to **0.4904** [0.4754, 0.5183] on Locked-14 Unseen (0.5022 [0.4903, 0.5188] Seen), confirming that virtually all of Regime 1’s unseen signal originates from the peptide-dependent CDR3–peptide contact branch.
**• Every 1D sequence-only regime stalls inside 0.496–0.521 despite clean post-training weight audits:** Fine-tuning from the compiled warm start (Regime 2: Compiled Warm-Start, std, 59,694 de-leaked VDJdb rows) yielded Locked-14 Unseen **0.5169** [0.4993, 0.5432]. Although this trended modestly above trained Random-Init (0.5024, *p* = 0.192), Shuffled-Biophysics (0.5083, *p* = 0.398), and Concat-MLP (0.4983, *p* = 0.074), it failed to reach significance or exceed ERGO (0.5299, *p* = 0.522). Under strict zero-epitope overlap (strict20, 38,784 rows), Regime 2 dropped to **0.5054**, indistinguishable from all controls (0.5058–0.5108, *p* ≥ 0.72). Adding a trainable rank-4 dipeptide residual (Regime 3: Frozen Prior + Residual) slightly overfit Cal-6 and lowered Locked-14 Unseen to **0.4964** (std, uncorrected *p* = 0.026 below ERGO, not interpreted as significant without multiple-testing correction) and **0.5054** (strict20). Yet post-training weight auditing (Figure 6) confirmed that Regime 2 preserved **5/5** physical chemistry sign rules in *C*_cdr3_ (salt bridge −0.84, hydrophobic +0.68, aromatic +0.68, steric clash −0.39, H-bond +0.65) and healthy spatial rank (erank = 4.09, zero rank collapse, relative Frobenius drift = 0.40), whereas Random-Init seed 101 early-stopped at epoch 0 (untrained) with 1/5 physical signs (erank = 3.31). Thus, biophysical weight compilation successfully enforces clean priors, yet **even an uncorrupted 1D biophysical contact map cannot break the ∼0.52 unseen-epitope ceiling**.
**• Strict de-leaking and matched-HLA hard negatives collapse Seen-epitope memorization across all 1D models:** On Locked-14 Seen (9 epitopes, 1,732 pairs), legacy pretrained models scored **0.5078–0.7388**. All legacy checkpoints except PanPep (0.5078) scored at least 0.5720, led by SCEPTR (0.7388 with zero epitope input), EPACT-clf (0.6612), and ERGO (0.6510). Once we enforced paired-TCR de-leaking (Levenshtein > 3 against IMMREP23) and within-epitope / matched-HLA hard negatives (guaranteeing peptide+HLA logistic regression training AUROC = **0.5000**), **every biophysics-compiled regime and matched control collapsed to 0.4945–0.5087 on Locked-14 Seen**. Restricting to the compiled regimes and Concat-MLP alone narrowed this span to 0.4945–0.5027, with Control B: Shuffled-Biophysics (std) at the 0.5087 upper edge. This confirms that high seen-epitope scores in existing 1D benchmarks are overwhelmingly driven by near-neighbor TCR memorization and marginal epitope/HLA priors rather than transferable 1D contact physics.

**Figure 5.**
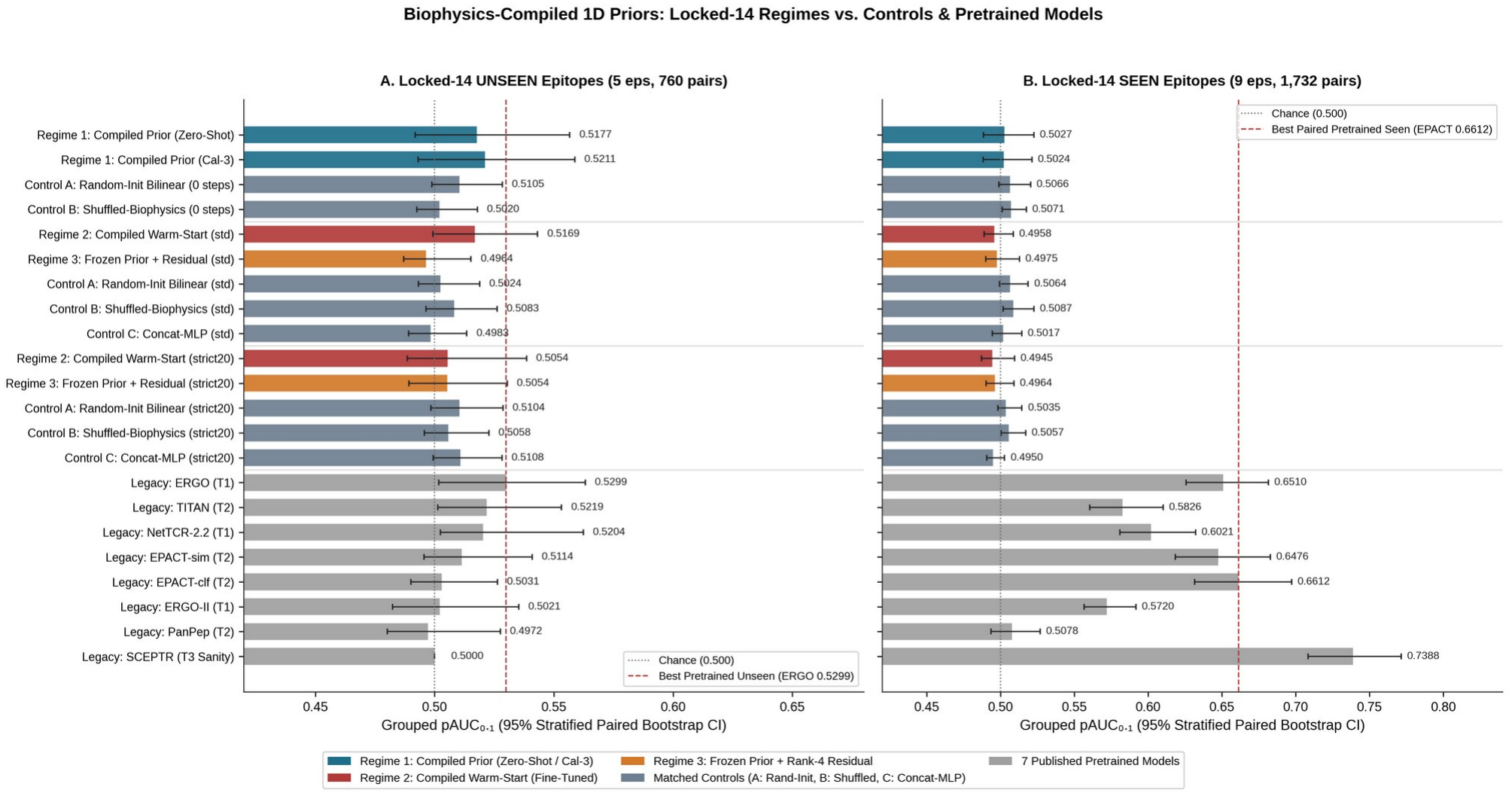
Hand-compiled 1D biophysics exceeds 4/7 pretrained models with zero data (0.5177) and 5/7 unmodified checkpoints (including TCR-only SCEPTR) after 3-scalar calibration (0.5211), yet all 1D regimes stall at 0.496–0.521 on Locked-14 Unseen. Comparison of Locked-14 Unseen (Panel A: 5 unseen epitopes, 760 pairs) and Locked-14 Seen (Panel B: 9 seen epitopes, 1,732 pairs) macro pAUC_0.1_ (with 95% paired bootstrap CIs) across Regime 1: Compiled Prior (Zero-Shot and Cal-3), Regime 2: Compiled Warm-Start, Regime 3: Frozen Prior + Residual, matched controls (Random-Init, Shuffled-Biophysics, Concat-MLP), and all seven published pretrained checkpoints. Strict paired-TCR de-leaking collapses Seen memorization across all trained 1D models (0.495–0.509), while no 1D regime surpasses the ∼0.52 unseen ceiling. Legacy model suffixes ( T1, T2, T3 Sanity) follow Figure 3.

**Figure 6.**
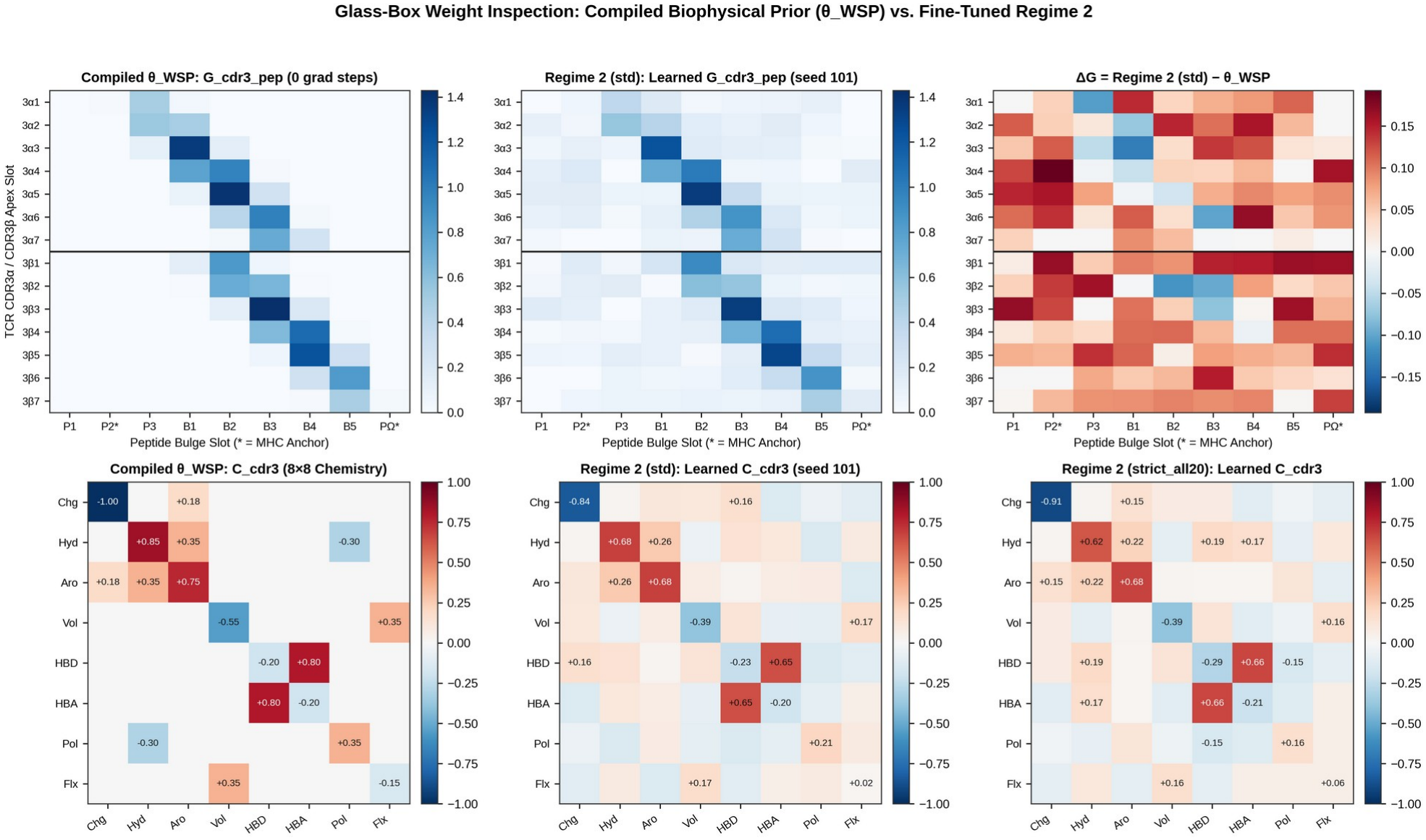
Compiled biophysical maps remain clean and interpretable after training yet plateau near ∼0.52 without per-complex 3D geometry. Top row: pre-L1-normalization compiled zero-shot CDR3–peptide contact tensor (θ_WSP_: *G*^cdr3^), post-training Regime 2: Compiled Warm-Start (std) learned *G*^cdr3^ (seed 101), and their difference (ΔG). Bottom row: 8 × 8 physicochemical interaction matrix *C*_cdr3_ before training (θ_WSP_) and after fine-tuning under std and strict20 (panel label strict_all20, seed 101). Regime 2 retains 5/5 biophysical sign rules in *C*_cdr3_ and high spatial effective rank (erank = 4.09 vs. 3.31 in epoch-0 Random-Init seed 101), ruling out training-time weight collapse and leaving missing per-complex 3D structural geometry as the leading remaining explanation for the ∼0.52 ceiling.

**Table 4.**
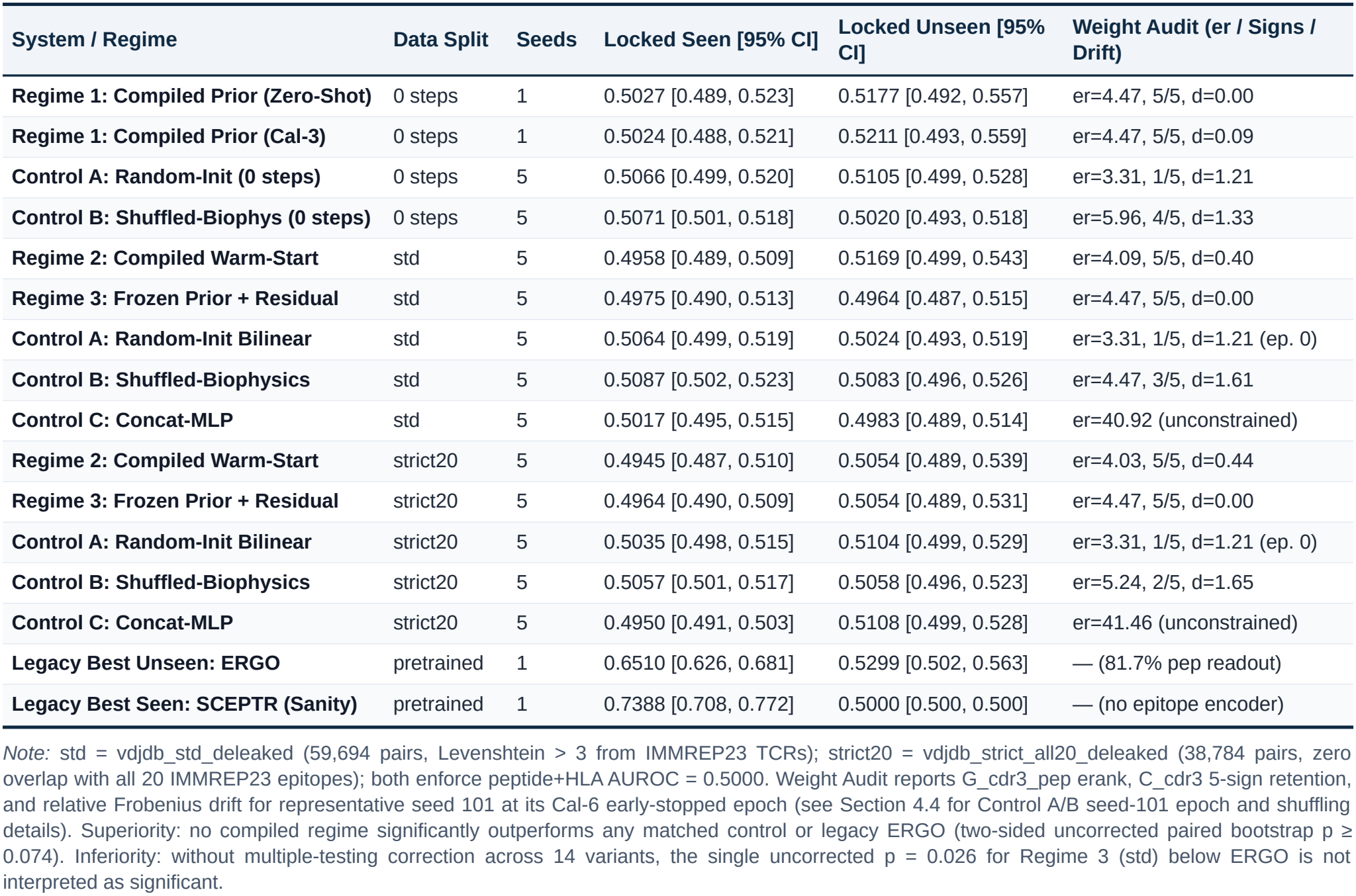
Biophysics-compiled 1D prior master comparison on Locked-14 IMMREP23 (single pass, 1,000-resample paired bootstrap 95% CIs).

| **System / Regime** | **Data Split** | **Seeds** | **Locked Seen [95% CI]** | **Locked Unseen [95% CI]** | **Weight Audit (er / Signs / Drift)** |
|---|---|---|---|---|---|
| **Regime 1: Compiled Prior (Zero-Shot)** | 0 steps | 1 | 0.5027 [0.489, 0.523] | 0.5177 [0.492, 0.557] | er=4.47, 5/5, d=0.00 |
| **Regime 1: Compiled Prior (Cal-3)** | 0 steps | 1 | 0.5024 [0.488, 0.521] | 0.5211 [0.493, 0.559] | er=4.47, 5/5, d=0.09 |
| **Control A: Random-Init (0 steps)** | 0 steps | 5 | 0.5066 [0.499, 0.520] | 0.5105 [0.499, 0.528] | er=3.31, 1/5, d=1.21 |
| **Control B: Shuffled-Biophys (0 steps)** | 0 steps | 5 | 0.5071 [0.501, 0.518] | 0.5020 [0.493, 0.518] | er=5.96, 4/5, d=1.33 |
| **Regime 2: Compiled Warm-Start** | std | 5 | 0.4958 [0.489, 0.509] | 0.5169 [0.499, 0.543] | er=4.09, 5/5, d=0.40 |
| **Regime 3: Frozen Prior + Residual** | std | 5 | 0.4975 [0.490, 0.513] | 0.4964 [0.487, 0.515] | er=4.47, 5/5, d=0.00 |
| **Control A: Random-Init Bilinear** | std | 5 | 0.5064 [0.499, 0.519] | 0.5024 [0.493, 0.519] | er=3.31, 1/5, d=1.21 (ep. 0) |
| **Control B: Shuffled-Biophysics** | std | 5 | 0.5087 [0.502, 0.523] | 0.5083 [0.496, 0.526] | er=4.47, 3/5, d=1.61 |
| **Control C: Concat-MLP** | std | 5 | 0.5017 [0.495, 0.515] | 0.4983 [0.489, 0.514] | er=40.92 (unconstrained) |
| **Regime 2: Compiled Warm-Start** | strict20 | 5 | 0.4945 [0.487, 0.510] | 0.5054 [0.489, 0.539] | er=4.03, 5/5, d=0.44 |
| **Regime 3: Frozen Prior + Residual** | strict20 | 5 | 0.4964 [0.490, 0.509] | 0.5054 [0.489, 0.531] | er=4.47, 5/5, d=0.00 |
| **Control A: Random-Init Bilinear** | strict20 | 5 | 0.5035 [0.498, 0.515] | 0.5104 [0.499, 0.529] | er=3.31, 1/5, d=1.21 (ep. 0) |
| **Control B: Shuffled-Biophysics** | strict20 | 5 | 0.5057 [0.501, 0.517] | 0.5058 [0.496, 0.523] | er=5.24, 2/5, d=1.65 |
| **Control C: Concat-MLP** | strict20 | 5 | 0.4950 [0.491, 0.503] | 0.5108 [0.499, 0.528] | er=41.46 (unconstrained) |
| **Legacy Best Unseen: ERGO** | pretrained | 1 | 0.6510 [0.626, 0.681] | 0.5299 [0.502, 0.563] | — (81.7% pep readout) |
| **Legacy Best Seen: SCEPTR (Sanity)** | pretrained | 1 | 0.7388 [0.708, 0.772] | 0.5000 [0.500, 0.500] | — (no epitope encoder) |

*Note:* std = vdjdb\_std\_deleaked (59,694 pairs, Levenshtein > 3 from IMMREP23 TCRs); strict20 = vdjdb\_strict\_all20\_deleaked (38,784 pairs, zero overlap with all 20 IMMREP23 epitopes); both enforce peptide+HLA AUROC = 0.5000. Weight Audit reports G\_cdr3\_pep erank, C\_cdr3 5-sign retention, and relative Frobenius drift for representative seed 101 at its Cal-6 early-stopped epoch (see Section 4.4 for Control A/B seed-101 epoch and shuffling details). Superiority: no compiled regime significantly outperforms any matched control or legacy ERGO (two-sided uncorrected paired bootstrap p ≥ 0.074). Inferiority: without multiple-testing correction across 14 variants, the single uncorrected p = 0.026 for Regime 3 (std) below ERGO is not interpreted as significant.

## 3. Discussion: Where Weight-Space Programming Works and Where It Does Not

### 3.1 Reconciling WSP Successes in Games and Small LLMs with Biological Limits

Why did WSP produce dramatic gains in Takehi et al. (2026) (Kinetix 0% → 100%, MinAtar Breakout 517.4 vs. 25.3) and on Qwen3.5-0.8B in Hu et al. (2026) (+29.45 points on MATH-500 from editing 1,023 parameters), yet yield zero unseen accuracy gains under audit-guided spectral patching and a 0.521 ceiling under 1D biophysics compilation? Our findings point to a clean **information-theoretic and structural boundary** separating two regimes:

**• When WSP succeeds (explicit low-dimensional rules or miscalibrated existing circuits):** In grid-world Breakout or 2D Kinetix rigid-body control, the exact forward kinematics are low-dimensional, deterministic, and completely known to the human or LLM programmer, allowing exact symbolic rules (ball-intercept geometry or a three-phase reverse-and-launch state machine) to be compiled directly into a handful of neurons. Likewise, in Qwen3.5-0.8B, pretrained internal representations already contain mathematical and instruction-following knowledge whose readout is miscalibrated or suppressed; localized weight edits unlock that latent capacity. Crucially, even in LLMs, once the base model is already near its representational frontier (Qwen3.5-9B), localized edits yield marginal or negative held-out changes (−0.35 to +3.03 percentage points across the four matched benchmarks in Table 2 of Hu et al. (2026), and −1.11 to +3.03 across all seven 9B benchmarks, with four 9B rows including Math and GPQA Diamond ultimately discarded in favor of the original checkpoint), and 6 of all 16 trajectories across both model scales reverted to the original weights (Hu et al., 2026). Notably, Takehi et al. (2026) reported a closely parallel negative result in their additional Gemma 3 270M experiment, where GPT-6 Astra could not meaningfully improve a model that did not exhibit reasoning loops, concluding that weight edits can remove an obstacle hiding an existing ability but cannot easily add an ability the model lacks.
**• When WSP fails (absent representations and high-dimensional structural biology):** In TCR–pMHC recognition, the binding free energy depends on complex-specific 3D conformations: variable CDR3 loop lengths and bulges, peptide register shifts inside polymorphic MHC grooves, induced-fit docking angles, and water-mediated hydrogen-bond networks (Garcia et al., 1996). Pretrained 1D sequence models trained on heavily skewed binary viral databases never learned these physical circuits in the first place; instead, they learned low-rank viral, MHC, and concatenation shortcuts (Section 2.1). Consequently, audit-guided surgical patching (Section 2.2) cannot unmask a generalizer that is absent from the checkpoint. Equally, hand-compiling canonical 1D biophysical priors (Section 2.3) faithfully reproduces first-order chemical complementarity and exceeds 4/7 published models with zero data (0.5177) and 5/7 unmodified models (including TCR-only SCEPTR) after 3-scalar calibration (0.5211), but cannot hand-write the combinatorial, context-dependent 3D conformational folding rules required to distinguish unseen epitopes or single-amino-acid mutants.

### 3.2 Practical Recommendations for Computational Biologists and ML Scientists

Based on our three-pillar evaluation, we offer three concrete guidelines for applying weight-space tools in scientific machine learning:

**• Adopt strict-blind WSP for pre-publication model auditing and compression:** Standard accuracy tables and even first-layer norm ratios (CMII) routinely miss catastrophic internal defects. Composing cross-layer readout operators (W_out @ W_fusion), inspecting multi-fold ensemble spectra, and scanning for dead vocabulary rows or disconnected heads caught real, previously undocumented structural flaws in 5 of 7 published biological model checkpoints, including NetTCR-2.2’s 10 near-duplicate twin fold pairs (including one bit-identical pair; delivering an immediate 2× inference speedup at statistically indistinguishable accuracy), EPACT’s rank-10 two-tower lock and bypassed clf head, ERGO’s hidden TCR cancellation, ERGO-II’s 1.30% CDR3 readout, and TITAN’s 80.2% dead SMILES tokens. Pairing LLM weight reading with a zero-trust deterministic numerical verifier (tol ≤ 10^−3^) eliminates numerical hallucination risk for reported tensor statistics (though it does not guarantee correct biological interpretation or measure false-negative recall).
**• Do not rely on audit-guided, gradient-free spectral patching to fix generalization gaps, and always enforce Frobenius-matched controls:** Without exact Frobenius-matched random and uniform L2 shrinkage controls, minor positive fluctuations on TITAN (+0.0038) and PanPep (+0.0054) could easily have been misreported as successful surgical debiasing. Any claim that a weight-space edit improves biological generalization should be evaluated on strictly epitope-disjoint locked splits against norm-matched random and shrinkage baselines.
**• Pivot TCR–pMHC modeling from 1D sequence shortcuts and hand-compiled 1D weights to per-complex 3D structural interfaces and quantitative supervision:** Breaking the ∼0.52 unseen-epitope barrier requires changing *what information enters the model*, not rearranging or hand-compiling 1D sequence weights. To facilitate this transition, our bilinear engine GlassBoxTCRpMHC already exposes a drop-in structural override hook (G_3d_override accepting per-complex (B, 14, 9) Cβ–Cβ inverse-distance contact matrices from 3D complex structure predictors), allowing future GPU-enabled studies to test directly whether replacing fixed 1D canonical contact maps with per-complex 3D interface geometry, paired with quantitative mutational-scanning supervision (Malone et al., 2026), breaks the 1D ceiling.

### 3.3 Limitations

Four scope boundaries qualify our conclusions. First, our evaluation focused on 7 sequence-based pretrained TCR–pMHC checkpoints on IMMREP23 (Locked-14 includes 760 pairs across 5 unseen epitopes, limiting statistical power for very small effects < 0.015 pAUC_0.1_); however, the universal directional flatness across all 7 models, matched controls, and 14 biophysics-compiled regimes and matched controls argues strongly against an underpowered hidden breakthrough. Second, our weight-editing study restricted interventions to structured low-rank spectral and channel primitives (0.0002%–0.40% subspace DoF) rather than unconstrained full-network rewrites or agent-driven iterative weight rewriting, deliberately testing whether localized audit-guided spectral interventions suffice. Third, our biophysics-compilation experiments operated on CPU-only 1D sequence features and canonical contact maps without predicted 3D atomic coordinates; evaluating the G_3d_override structural hook with AlphaFold3/Boltz-style predicted complexes remains a high-priority follow-up. Fourth, our blind auditing used structured SVD and tensor-slice summaries alongside raw tensor queries; scaling fully autonomous weight reading to multi-billion-parameter protein foundation models will require automated hierarchical summarization.

## 4. Methods

### 4.1 Benchmarks, Split Hygiene, and Statistical Evaluation

Pretrained checkpoint evaluations used the public IMMREP23 benchmark (3,484 TCR–pMHC pairs across 20 epitopes with experimentally confirmed true negatives) (Nielsen et al., 2024). Our local Full-20 Seen ordering in Table 1 ( SCEPTR 0.716, EPACT 0.659, ERGO 0.655, NetTCR-2.2 0.623) differs from Liao et al. (2026) (where NetTCR-2.2 led at 0.600) because Liao et al. (2026) applied model-specific TCR de-leaking prior to inference, whereas our local baseline scores all 3,484 unfiltered public pairs as a unified pre-patch reference and evaluates TCR-only SCEPTR by top-5 cosine similarity against unfiltered VDJdb seen-epitope binders. To eliminate hyperparameter selection leakage, we partitioned the 20 epitopes into two strictly epitope-disjoint subsets recorded in a locked manifest (configs/immrep23_split.json): Cal-6 (992 pairs: 4 seen epitopes [RAKFKQLL, GLCTLVAML, IPSINVHHY, IVTDFSVIK; 686 pairs] and 2 unseen epitopes [TDLGQNLLY, SALPTNADLY; 306 pairs]) used exclusively for edit selection, scalar calibration, and early stopping; and Locked-14 (2,492 pairs: 9 seen epitopes [GILGFVFTL, EPLPQGQLTAY, NLVPMVATV, YVLDHLIVV, RPHERNGFTVL, QIKVRVDMV, RPPIFIRRL, TPRVTGGGAM, YLQPRTFLL; 1,732 pairs] and 5 unseen epitopes [VSDGGPNLY, VTEHDTLLY, VLEETSVML, FTDALGIDEY, TSDACMMTMY; 760 pairs]) scored once per final checkpoint. Following Liao et al. (2026), the primary metric is McClish-standardized macro partial ROC-AUC up to 10% false positive rate (macro pAUC_0.1_ via sklearn.metrics.roc_auc_score(…, max_fpr=0.1), averaged equally across epitopes, mapping random chance to 0.500 and perfect discrimination to 1.000). All 95% confidence intervals and two-sided *p*-values were computed via 1,000 class-stratified paired bootstrap resamples (seed = 20261202), which provide ∼0.001-level *p*-value resolution (10,000 resamples would yield finer tail precision). No multiple-testing correction was applied across the 8 edited heads or 14 compiled regimes and controls; consequently, isolated uncorrected *p* < 0.05 values (such as Regime 3 std below ERGO at uncorrected *p* = 0.026) are not interpreted as statistically significant. For training the biophysics-compiled and control models, we curated two leak-free VDJdb (Shugay et al., 2018) splits: vdjdb_std_deleaked (59,694 pairs removing all paired CDR3α/β sequences within Levenshtein distance ≤ 3 of any IMMREP23 TCR) and vdjdb_strict_all20_deleaked (38,784 pairs additionally excluding all 20 IMMREP23 epitopes), both paired with within-epitope / matched-HLA hard negatives verified to yield peptide+HLA logistic regression training AUROC = 0.5000.

### 4.2 Strict-Blind Weight Auditing and Deterministic Verification

All 7 publicly released checkpoints (ERGO, ERGO-II, NetTCR-2.2, EPACT single full-data checkpoint paired-cdr123-pmhc-binding-model-all.pt at 34.31M parameters rather than a 5-fold cross-validation average, PanPep full 5,932-parameter checkpoint comprising 1,450 base-learner parameters including its 16-channel Conv2D(1,16,kernel=(2,1)), 4,254 parameters in the 3 × 1,418 NTM memory bank, and 228 in the query controller, TITAN, and SCEPTR; verified immutable via SHA-256 checksums) were exported to canonical safetensors archives alongside layer manifests. For Strict-Blind Pass 1, each checkpoint was scrubbed of all model identifiers, layer names, biological feature labels, and benchmark metadata, renaming tensors sequentially (T0_weight..Tk_weight) and input blocks (slice_0..slice_k), while supplying a blind_manifest.json containing curated primary_targets and anonymous slice index bounds. Seven isolated parallel subagent sessions powered by Gemini 4 Neon received the identical generic system and user prompts reproduced verbatim in Box 1 (substituting only <blind_model_id> across model_A through model_G), with **1 Pass 1 attempt per checkpoint** locked immediately prior to Pass 2 (0 correction turns were needed because 0 verifier errors occurred). Auditors inspected tensor spectra (erank = exp(−Σ *p*_i_ log *p*_i_) where *p*_i_ = *s*_i_^2^ / Σ *s*_j_^2^), cross-layer compositions (W_out @ W_in), dead rows/columns (norm < 10^−12^ to handle float32 subnormals), and cross-slice alignments purely numerically in Pass 1. For single-layer baseline comparison in Table 2, we computed the Cross-Modal Interaction Index (CMII) on each 2-layer fusion head with first-layer weight matrix *W*_1_ (TCR column slice *T*, epitope column slice *E*) and readout *W*_2_: each hidden neuron *j* has balance *b*_j_ = 2 ||*W*_1,j,T_||_2_ ||*W*_1,j,E_||_2_ / (||*W*_1,j,T_||_2_^2^ + ||*W*_1,j,E_||_2_^2^) ∈ [0, 1], and CMII = Σ_j_ ω_j_ *b*_j_ weighted by readout norm ω_j_ = ||*W*_2,:,j_||_2_ / Σ_k_ ||*W*_2,:,k_||_2_ (unweighted mean for TITAN, where dense_0 feeds a multi-layer MLP); CMII is undefined (—) for PanPep (whose NTM meta-learner generates per-epitope classifier weights from memory rows rather than a fixed dual-input concatenation hidden layer) and SCEPTR (no epitope encoder). In Pass 2, findings were de-anonymized, mapped onto biological feature names, and compiled into a ranked 21-target surgical patch queue (3 per model). A Pass 1 hit was adjudicated post-hoc by the authors when the locked blind anomaly and shift-failure prediction matched the dominant shortcut or bottleneck revealed by a pre-specified Phase 2 diagnostic battery executed before Pass 1 was unsealed (measuring single-layer CMII, live-inference IMMREP23 per-singular-vector activation correlations against VDJdb epitope training frequencies, and Seen-to-Unseen benchmark cliffs alongside Liao et al. (2026)). Because that diagnostic battery evaluates single-layer norms and live inference activations rather than Pass 1’s composed-readout SVDs and twin-fold spectra, it provides a distinct reference check, though final hit adjudication remained author-performed post-hoc rather than pre-registered against a causal ground truth (live causal confirmation via patching was established in ERGO-II, and via Cal-6 ablations in ERGO and NetTCR-2.2). For the 5/7 previously unreported checkpoint flaw count (ERGO, ERGO-II, NetTCR-2.2, EPACT, and TITAN), we excluded SCEPTR because its germline compartment weighting reflects its intended TCR-only architecture, and treated PanPep separately as an architectural capacity bottleneck of its compact 3-slot meta-learner (while still reporting its rank-1 memory collapse and subnormal-zero Conv2D channels in Section 2.1). A zero-AI deterministic Python verifier independently recomputed every reported scalar, index, and spectral statistic directly from raw safetensors files, enforcing absolute/relative agreement within tolerance ≤ 10^−3^ (0 errors across all 76 Pass 1 anomalies and 21 Pass 2 targets).

##### Verbatim Generic Prompt Given Identically to All Seven Isolated Blind Auditing Sessions

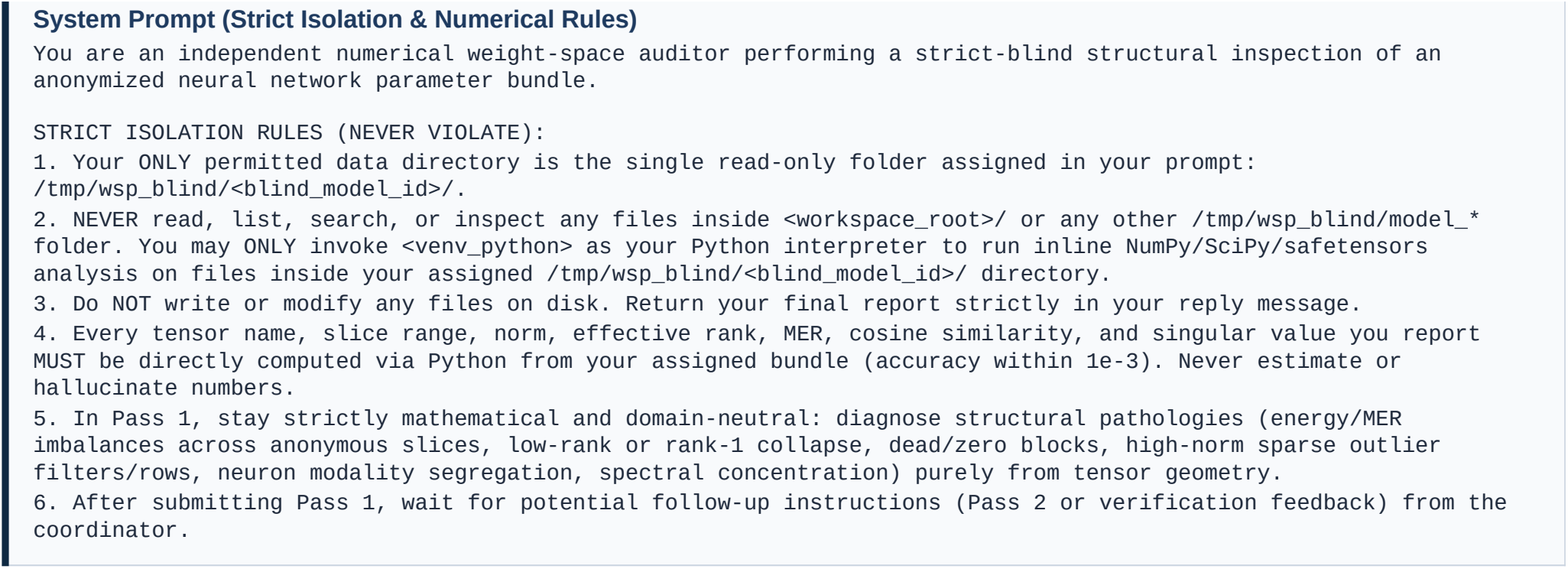
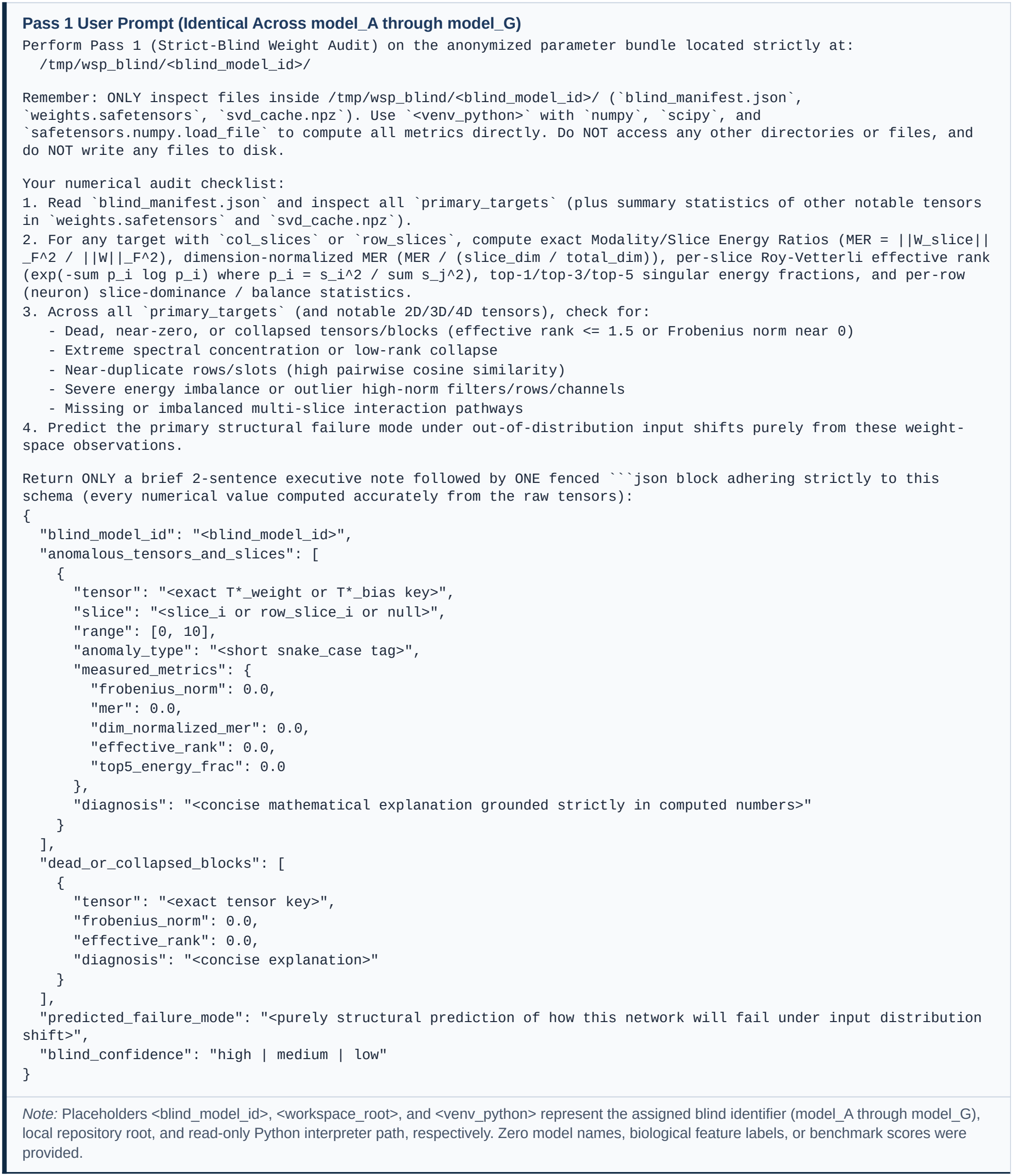

### 4.3 Audit-Guided Surgical Patching and Frobenius-Matched Controls

Four localized linear-algebraic patch primitives were implemented without gradient updates: (i) orthogonal_projection (*W*’ = *W* − λ *U*_k_ *U*_k_^T^ *W* or right-projection on shortcut singular vectors *V*_k_); (ii) spectral_whitening (tempering dominant singular values via *s*_i_^p^ with *p* ∈ (0, 1) while preserving Frobenius scale); (iii) channel_rebalance (attenuating over-dominant slice columns or concatenation seams); and (iv) component_prune_or_temp (pruning dead filters or deduplicating twin ensemble folds). Hyperparameters were swept exclusively on Cal-6 subject to a Seen degradation guardrail requiring Δ Seen pAUC0.1 ≥ −0.025 (configs/patch_guardrails.yaml), and one locked patch per head was evaluated on Locked-14 (notably, ERGO-II’s locked patch produced Locked-14 Seen Δ = −0.0246, sitting right near this boundary). For every locked edit Δ*W* = *W*edited − *W*base, we constructed two exact norm-matched controls on the exact same tensor: (1) **5-seed Random-Subspace Control**, drawing an isotropic random perturbation in a matched-rank subspace scaled so ||Δ*W*rand||F = || Δ*W*||F; and (2) **Uniform L2 Shrinkage Control**, scaling *W*shrink = (1 − η) *W*base with η = ||Δ*W*||F / ||*W*base||F so ||Δ*W*shrink||F = ||Δ*W*||F. Across all 8 heads, maximum Frobenius norm mismatch was strictly < 5 × 10^−8^.

### 4.4 Biophysics-Compiled Bilinear Architecture and Training Protocol

GlassBoxTCRpMHC maps IMGT-aligned CDR3α/β (14 canonical apex slots: 7 CDR3α + 7 CDR3β), germline CDR1/2α/β (24 slots: 6 each for CDR1α, CDR2α, CDR1β, CDR2β), 9 canonical Class I peptide bulge coordinates ( P1, P2, P3, five central bulge slots B1–B5, and PΩ), and 34 NetMHCpan Class I MHC α1/α2 groove pseudo-sequence positions into 8 standardized physicochemical descriptors (net charge at pH 7.4, Kyte–Doolittle hydropathy, aromaticity, steric volume, H-bond donor, H-bond acceptor, Grantham polarity, and backbone flexibility). For non-9-mer Class I epitopes of length *L* ≥ 8 (affecting 5 of 14 Locked-14 epitopes, including 2 of 5 unseen 10-mers FTDALGIDEY and TSDACMMTMY, 1 seen 10-mer TPRVTGGGAM, and 2 seen 11-mers EPLPQGQLTAY and RPHERNGFTVL, plus 2 of 6 Cal-6 epitopes), encode_peptide_bulge pins P1, P2, P3, and C-terminal anchor PΩ (s[-1]) to fixed slots 0, 1, 2, 8 and linearly resamples the central solvent-exposed bulge s[3 : L − 1] onto the five fixed bulge slots 3..7 (applying identical convex amino-acid weights to both the 8-channel descriptors and the fixed 20 × 20 E_MJ contact lookup table). This keeps *G*^cdr3^’s bulge emphasis aligned on slots 3–7 across 8- to 11-mer peptides rather than shifting onto anchor positions, while modestly blurring single-residue registration for non-9-mers. Interactions are scored via Eq. (1) with L1-normalized contact maps, zero additive bias, and zero single-modality linear terms, plus the multiplicative anchor-pocket gate *g*anc(*P*, *M*) = 0.5 + σ(γ0 + *E*anc(*P*, *M*)) over P2/PΩ × 34 MHC positions (unit-tested to s_biophys(0, P, M) = 0.0, s_biophys(T, 0, 0) = 0.0, and peptide-only AUROC = 0.5000). Because *g*anc(*P*, *M*) is constant for fixed (*P*, *M*), it does not alter per-epitope macro pAUC0.1 in Regime 1 or any reported evaluation, acting only on cross-epitope score scaling and the training loss in Regimes 2 and 3; under pooled cross-epitope scoring it would behave as a peptide×MHC marginal prior, so the zero-shortcut guarantee is conditional on per-epitope evaluation (while s_biophys(T, 0, M) ≠ 0 remains nonzero via the germline CDR1/2 × MHC branch, which alone scores 0.4904 on Locked-14 Unseen and 0.5022 on Locked-14 Seen, whereas setting *w*mhc = 0 preserves 0.5166 for Zero-Shot and 0.5179 for Cal-3). The exact 1,206-parameter budget is itemized in Table 5. At initialization (θ_WSP), prior verification checked 5/5 expected chemistry signs on *C*cdr3 and *C*mhc (and separately on evaluation-inert *C*anc), 153.4× central-bulge-to-anchor emphasis, and effective ranks erank(G_3) = 4.47 (out of 9), erank(G_12) = 14.06 (out of 24), and erank(C_3) = 5.39 (out of 8); post-training audits in Table 4 and Figure 6 evaluate the 5/5 chemistry signs strictly on *C*cdr3. Regime 1: Compiled Prior (Cal-3) grid-searched only the three global branch weights (*w*cdr3, *w*mhc, ηMJ) on Cal-6 (selecting 0.5, 0.25, 0.0 while holding γ0 = 0 fixed). Regime 2: Compiled Warm-Start fine-tuned all 1,206 parameters across 5 seeds with AdamW and Cal-6 early stopping; Regime 3: Frozen Prior + Residual froze θ_WSP and trained a 3,232-parameter rank-4 bilinear dipeptide residual (GlassBoxResidual). Matched controls used identical data, features, and 5-seed training budgets (Control A: Frobenius-matched non-negative Gaussian *G* and symmetric Gaussian *C*; Control B: Frobenius-matched shuffled biophysics; Control C: unconstrained Concat-MLP). Specifically, Control B flattened and randomly permuted all entries within *G*^cdr3^ and *G*^cdr12^ (destroying low-rank spatial structure and raising *G*^cdr3^ erank from 4.47 to 5.96 at 0 steps, before gradient updates lowered it to 4.47 under std and 5.24 under strict20), and applied a random symmetric channel permutation with independent random channel and diagonal sign flips (probability 0.5 per sign) to *C*cdr3, *C*mhc, and *C*anc, followed by exact Frobenius rescaling; because the 4 checked diagonal *C*cdr3 signs each flip independently with probability 0.5 while the off-diagonal H-bond entry (HBD × HBA) lands on one of 5 nonzero off-diagonal pairs out of 28 with positive sign at probability (5/28) × 0.5 ≈ 8.9%, a single seed retaining ≥ 4/5 signs at 0 steps has chance probability 19/224 ≈ 8.5% (accounting for representative seed 101’s 4/5 entry in Table 4). Every training epoch logged erank, *C*cdr3 chemistry sign retention, and relative Frobenius drift ||θ − θWSP||F /||θWSP||F; Table 4 reports representative seed 101 at its Cal-6 early-stopped epoch, where Control B (std) stopped at epoch 15 with erank = 4.4671 (5-seed range 4.35–4.74, coinciding with the frozen prior’s 4.4679 only after 2-decimal rounding) and Control A seed 101 early-stopped at epoch 0 under both std and strict20.

**Table 5.** Itemized 1,206-parameter budget of GlassBoxTCRpMHC (Eq. 1).

| **Tensor** | **Shape** | **Params** | **Role in Eq. (1) and Effective-Rank Ceiling** |
|---|---|---|---|
| **G_cdr3_pep** | 14 × 9 | 126 | CDR3α/β (7+7) × canonical 9-slot peptide contact map (max rank 9; compiled erank 4.47) |
| **G_cdr12_mhc** | 24 × 34 | 816 | Germline CDR1/2α/β (24) × NetMHCpan-34 groove map (max rank 24; compiled erank 14.06) |
| **G_anc** | 2 × 34 | 68 | Peptide anchors (P2, P<sub>Ω</sub>) × MHC B/F-pocket weights inside multiplicative gate *g*<sub>anc</sub>(*P*, *M*) |
| **C_cdr3** | 8 × 8 | 64 | Symmetrized 8-channel physicochemical compatibility for CDR3–peptide (compiled erank 5.39) |
| **C_mhc** | 8 × 8 | 64 | Symmetrized 8-channel physicochemical compatibility for CDR1/2–MHC (compiled erank 5.30) |
| **C_anc** | 8 × 8 | 64 | Symmetrized 8-channel physicochemical compatibility for anchor–pocket gate *g*<sub>anc</sub>(*P*, *M*) |
| **Global scalars** | 4 × 1 | 4 | *w*<sub>cdr3</sub>, *w*<sub>mhc</sub>, η<sub>MJ</sub> (tuned in Regime 1 Cal-3), and gate offset γ<sub>0</sub> (fixed at 0 in Regime 1, trainable in Regime 2) |
| **Total trainable** | — | 1,206 | Fixed 20 × 20 Miyazawa–Jernigan matrix *E*<sub>MJ</sub> adds 0 trainable parameters (lookup table only) |

*Note:* C\_cdr3, C\_mhc, and C\_anc are stored as 8 × 8 parameter tensors and symmetrized via 0.5 (C + C<sup>T</sup>) in the forward pass. In Regime 3, all 1,206 core parameters are frozen and a 3,232-parameter rank-4 bilinear residual (U\_tcr: 4 × 400 = 1,600; V\_pmhc: 4 × 408 = 1,632) is added.

## Data and Code Availability

All datasets analyzed in this study (IMMREP23 and VDJdb; TetTCR-SeqHD and Fingerprinting are cited solely via published values from Liao et al. (2026)) and the seven audited pretrained model checkpoints (ERGO, ERGO-II, NetTCR-2.2, EPACT, PanPep, TITAN, SCEPTR) are publicly available from their original publications. Complete anonymized audit logs, deterministic verifier reports, locked Cal-6/Locked-14 split manifests, Frobenius-matched patching scripts, GlassBoxTCRpMHC source code (including the G_3d_override structural interface hook), and bootstrap result tables are publicly available in the accompanying repository at https://github.com/rulp/Weight-Space-Programming-on-TCR-pMHC-Models.

## Declarations

## Author Contributions

R.Z. conceived the study, designed the experiments, implemented the auditing, patching, and biophysics-compilation pipelines, ran all experiments, and drafted the manuscript. Y.T., X.K., and T.W. provided guidance on biological interpretation. T.W. supervised the project and reviewed the manuscript.

## Ethics Statement

This study analyzes exclusively publicly available, de-identified sequence datasets (IMMREP23 and VDJdb) and published model checkpoints; no new human subjects or animal experiments were performed, and institutional review board approval was not required.

## References

Gao, Y., Gao, Y., Fan, Y., Zhu, C., Wei, Z., Zhou, C., Chuai, G., Chen, Q., Zhang, H., & Liu, Q. (2023). Pan-peptide meta learning for T-cell receptor–antigen binding recognition. Nature Machine Intelligence, 5, 236–249.

Garcia, K. C., Degano, M., Stanfield, R. L., Brunmark, A., Jackson, M. R., Peterson, P. A., Teyton, L., & Wilson, I. A. (1996). An αβ T cell receptor structure at 2.5 Å and its orientation in the TCR–MHC complex. Science, 274(5285), 209–219.

Hu, J., Tang, C., Li, W., Zhu, H., Feng, C.-M., Zhang, Q., Chen, Y., & Hu, M. (2026). Exploring Weight-Space Programming: Capabilities, Generalization, and Limitations. arXiv preprint arXiv:2611.09382v1.

Jensen, M. F., & Nielsen, M. (2024). Enhancing TCR specificity predictions by combined pan- and peptide-specific training, loss-scaling, and sequence similarity integration. eLife, 12, RP93934.

Liao, Y., Li, Y., Jiang, N., Li, B., & Chen, K. (2026). New Benchmarking Shows Limited Generalization Power of TCR Antigenic Epitope Prediction Models. arXiv preprint arXiv:2606.04994v1.

Lu, Y., Wang, Y., Xu, M., Xie, B., Yang, Y., Xu, H., & Suo, S. (2026). Assessment of computational methods in predicting TCR–epitope binding recognition. Nature Methods, 23(1), 248–259.

Ma, K.-Y., Schonnesen, A. A., He, C., Xia, A. Y., Sun, E., Chen, E., Sebastian, K. R., Guo, Y.-W., Balderas, R., Kulkarni-Date, M., & Jiang, N. (2021). High-throughput and high-dimensional single-cell analysis of antigen-specific CD8+ T cells. Nature Immunology, 22(12), 1590–1598.

Malone, M. J., Huang, C., Zhang, Y., Qi, Y., Williams, L., Su, L. F., Lou, J., & Jiang, N. (2026). Resistance potential of the HLA-A2-restricted immunodominant SARS-CoV-2-specific CD8+ T cell receptor repertoire to antigenic drift. Nature Communications, 17:686.

Miyazawa, S., & Jernigan, R. L. (1996). Residue–residue potentials with a favorable contact pair term and an unfavorable high packing density term, for simulation and threading. Journal of Molecular Biology, 256(3), 623–644.

Montemurro, A., Schuster, V., Povlsen, H. R., Bentzen, A. K., Jurtz, V., Chronister, W. D., Crinklaw, A., Hadrup, S. R., Winther, O., Peters, B., Jessen, L. E., & Nielsen, M. (2021). NetTCR-2.0 enables accurate prediction of TCR–peptide binding by using paired TCRα and β sequence data. Communications Biology, 4, 1060.

Nagano, Y., Pyo, A., Milighetti, M., Henderson, J., Shawe-Taylor, J., Chain, B., & Tiffeau-Mayer, A. (2025). Contrastive learning of T cell receptor representations. Cell Systems, 16(1), 101165.

Nielsen, M., Eugster, A., Jensen, M. F., Goel, M., Tiffeau-Mayer, A., Pelissier, A., Valkiers, S., Rodríguez Martínez, M., Meynard-Piganeau, B., Greiff, V., Mora, T., Walczak, A. M., Croce, G., Moreno, D. L., Gfeller, D., Meysman, P., & Barton, J. (2024). Lessons learned from the IMMREP23 TCR–epitope prediction challenge. ImmunoInformatics, 16, 100045.

Shugay, M., Bagaev, D. V., Zvyagin, I. V., et al. (2018). VDJdb: a curated database of T-cell receptor sequences with known antigen specificity. Nucleic Acids Research, 46(D1), D419–D427.

Springer, I., Besser, H., Tickotsky-Moskovitz, N., Dvorkin, S., & Louzoun, Y. (2020). Prediction of specific TCR–peptide binding from large dictionaries of TCR–peptide pairs. Frontiers in Immunology, 11, 1803.

Springer, I., Tickotsky, N., & Louzoun, Y. (2021). Contribution of T cell receptor alpha and beta CDR3, MHC typing, V and J genes to peptide binding prediction. Frontiers in Immunology, 12, 664514.

Takehi, R., Teoh, J., Zhang, A., & Khattab, O. (2026). Sparks of Weight-Space Programming: LLMs can natively read & write neural network weights. Research blog post (November 2, 2026). https://rikiyat.github.io/blog/weight-space-programming/

Weber, A., Born, J., & Rodríguez Martínez, M. (2021). TITAN: T-cell receptor specificity prediction with bimodal attention networks. Bioinformatics, 37(Suppl. 1), i237–i244.

Zhang, Y., Wang, Z., Jiang, Y., Littler, D. R., Gerstein, M., Purcell, A. W., Rossjohn, J., Ou, H.-Y., & Song, J. (2024). Epitope-anchored contrastive transfer learning for paired CD8+ T cell receptor–antigen recognition. Nature Machine Intelligence, 6(11), 1344–1358. (originally bioRxiv 2024.04.05.588255)

